# Prognostic and Predictive Value of an Inflammatory Fibroblast Gene Signature in Inflammatory Bowel Disease

**DOI:** 10.64898/2026.12.05.771582

**Authors:** Xiaoxi Huang, Yu-nan Li, Chenghai Zhang, Meng Liu, Bang Fang, Ying Li, Xia Ling, Hongjin Wu, Juehua Yu

**Author notes:** Correspondence: Hongjin Wu, Juehua Yu. These authors contributed equally to this work (Xiaoxi Huang, Yu-nan Li).

## Abstract

**Background:** High mucosal expression of inflammatory fibroblast genes has been linked to failure of anti-tumor necrosis factor therapy. Whether this association depends on the treatment received is unclear.

**Methods:** We quantified inflammatory fibroblasts in single-cell datasets using an eight-gene signature (SIG8). In bulk biopsies from four discovery cohorts and three ulcerative colitis trials, we assessed whether SIG8 expression predicted short-term outcomes. Post hoc analyses examined outcomes on placebo, treatment interactions and discrimination beyond a mucosal inflammation score (INFLAM6).

**Results:** Inflamed mucosa contained a higher proportion of inflammatory fibroblasts than uninvolved mucosa. In 36 patients treated with adalimumab, this proportion correlated with whole-biopsy SIG8 (ρ = 0.72), but neither measure distinguished patients who achieved remission. Among 507 patients receiving active treatment in the external trials, the pooled area under the receiver operating characteristic curve for adverse outcomes was 0.662 (95% CI, 0.599-0.719). For all four endpoints, the 95% CI for the change in cross-validated discrimination with SIG8 added to INFLAM6 included zero. In UNIFI placebo recipients, the odds ratio for nonhealing per SD of SIG8 was 2.29 (95% CI, 1.40-3.74) before and 1.19 (0.55-2.56) after adjustment for INFLAM6. The treatment interaction odds ratio was 0.89 (0.49-1.59).

**Conclusions:** Higher SIG8 expression was associated with poorer outcomes, including nonhealing on placebo. Whether SIG8 adds prognostic information beyond inflammation or identifies patients who benefit more from ustekinumab remains uncertain.

**Key Messages:**

- **What is already known?** Inflammatory fibroblasts have been linked to anti-TNF failure, but whether this association depends on the treatment received remains unclear.
- **What is new here?** Higher SIG8 expression was associated with poorer outcomes even on placebo, and no external trial showed a clear gain in discrimination beyond a mucosal inflammation score.
- **How can this study help patient care?** The available evidence does not support using SIG8 to select a biologic for an individual patient.

## Introduction

When mucosal inflammation persists despite treatment, clinicians often switch to a biologic with a different mechanism of action. A marker of poor outcome on the first drug can guide that choice only if the relative benefit of the alternatives varies with the marker [1, 2]. Induction remission rates in IBD range from approximately 15% to 50% [3]. Among patients with Crohn’s disease (CD), 13% to 40% do not respond to anti-TNF therapy, and 23% to 46% of initial responders lose response within a year [4, 5].

Several single-cell studies have identified inflammatory fibroblasts in the intestinal mucosa of patients with IBD [6–8]. Smillie et al. termed these cells inflammation-associated fibroblasts (IAFs) [6]. Related findings include the GIMATS cellular module in Crohn’s disease [8], a tissue pathotype associated with treatment failure [9], and increased mucosal expression of oncostatin M (OSM) in patients who subsequently failed anti-TNF therapy [10].

A fibroblast gene signature has since been proposed to predict anti-TNF response [11], and phase 2 studies of anti-TL1A therapy have used a companion diagnostic to select patients [12]. Interpreting a fibroblast signature in a mucosal biopsy poses a particular difficulty. Several of the genes are also expressed by epithelial and myeloid cells. Higher expression in a biopsy may therefore reflect more extensive inflammation even when the proportion of inflammatory fibroblasts is unchanged.

We examined an eight-gene fibroblast signature (SIG8) at two levels. In single-cell studies of ulcerative colitis (UC) and CD, we quantified inflammatory fibroblasts and assessed their association with remission after adalimumab in TAURUS [13]. In bulk biopsies, we asked whether SIG8 expression added prognostic information beyond a mucosal inflammation score. Two placebo-controlled trials also allowed us to test whether the treatment effect varied with baseline SIG8.

## Methods

### Data sources

We analyzed publicly available, deidentified data from studies with ethics approval and informed consent as reported in the original publications. No additional ethics approval was required. We analyzed each cohort separately (Table 1 and Supplementary Table 2).

**Table 1.** Study populations and biopsy datasets.

| **Dataset** | **Species / tissue** | **Design** | **N** | **Role in this study** |
|---|---|---|---|---|
| Smillie et al. 2019 (SCP259) | Human colon, UC | Healthy, non-inflamed, inflamed biopsies | 365,492 cells deposited; 12 healthy + 18 UC subjects | Calibration and cell-type comparisons |
| Martin et al. 2019 (GSE134809) | Human ileum, CD | Involved vs uninvolved, paired | 22 tissue samples, 11 patients | Paired ileal comparisons and GIMATS analysis |
| Kinchen et al. 2018 (GSE114374), human | Human colon, UC | Healthy vs UC, stroma-enriched, pre-normalised | 2 pooled libraries per condition | Descriptive analysis of pooled samples |
| Joint integration (Smillie + Martin) | Human | scVI integration of circuit compartments | 68,476 cells | Joint clustering |
| GSE12251 | Human colon biopsies, UC | Pretreatment bulk, infliximab response | n = 23 (12 R / 11 NR) | Infliximab discovery |
| GSE16879 | Human biopsies, UC + CD | Pretreatment bulk, infliximab response | UC 24 (8 R / 16 NR), CD 37 (20 R / 17 NR) | Infliximab discovery by disease |
| GSE23597 | Human colon biopsies, UC | Pretreatment bulk, infliximab response | 31 patients (24 R / 7 NR), 32 biopsies | Infliximab discovery |
| GSE73661 | Human colon biopsies, UC | Pretreatment bulk, infliximab and vedolizumab response; severity stratum | Infliximab 23 (8 R / 15 NR), Mayo-3 subset 19. Vedolizumab 41 (9 R / 32 NR) | Discovery and severity analyses |
| PURSUIT-SC (GSE92415) | Human colon mucosa, UC | Pretreatment bulk, golimumab induction (placebo-controlled); week-6 clinical response | Golimumab n = 59 (32 R / 27 NR); placebo n = 28 | External and placebo comparisons |
| PROgECT (GSE212849) | Human sigmoid biopsies, UC | Pretreatment bulk, golimumab (single-arm); week-6 mucosal healing (primary), clinical remission (sensitivity) | n = 84 (21 healed / 63 not healed; 11 remitters) | External validation |
| UNIFI (GSE206285) | Human sigmoid biopsies, UC | Ustekinumab induction vs placebo, week-8 remission and mucosal healing | Remission, 49/364 on ustekinumab and 14/186 on placebo. Healing, 56/358 and 27/184, respectively. | External and placebo comparisons |
| TAURUS (Thomas et al. 2024) | Human ileum/colon biopsies, CD + UC | Adalimumab (biologic-naïve), paired pre/post treatment, remission labels | 41 individuals, 36 eligible patients | Prespecified single-cell analysis |

R, responder. NR, nonresponder. Counts refer to patients unless otherwise specified. UNIFI denominators differ by endpoint.

### Single-cell processing and annotation

We used deposited cell labels where available and canonical markers otherwise. Supplementary Methods S9 describes quality control and annotation for each cohort.

### Single-cell scoring and calibration of the eight-gene signature

SIG8 comprises IL11, IL13RA2, CHI3L1, MMP3, MMP10, IL6, CXCL1 and CXCL5, selected from fibroblast markers reported by Smillie et al. [6] and Martin et al. [8]. IL24 was absent from the Smillie matrix and was included only in the nine-gene bulk comparator (SIG9). We used Smillie for calibration. Neither Kinchen nor TAURUS contributed to marker selection or calibration.

We ranked gene expression within each cell using AUCell and chose the threshold that maximized Youden’s J against the published inflammatory fibroblast annotation in Smillie. We applied this threshold (T) to the other human cohorts and to mouse orthologs, with sensitivity analyses at 0.9 × T and 1.1 × T (Supplementary Methods S9).

### Patient-level statistics

We defined inflammatory fibroblast burden as the proportion of fibroblasts scoring at or above T. We used Wilcoxon signed-rank tests for paired tissue samples in Martin and Smillie and Mann–Whitney tests for comparisons with healthy controls. For Smillie, we estimated percentile intervals from 2,000 bootstrap samples, resampling patients with paired biopsies together and controls separately. The three-group Kruskal–Wallis analysis was descriptive because it ignored pairing. We report pooled cell proportions and the donor-pooled Kinchen libraries descriptively.

### Pseudobulk differential expression

We compared pseudobulk expression profiles using DESeq2 (PyDESeq2). In Martin, we repeated the comparison after excluding mural cells from the reference group (Supplementary Methods S9 and Supplementary analyses S3 and S10).

### Discovery cohorts and bulk signature scores

We analyzed pretreatment biopsies from four infliximab cohorts (GSE12251, GSE16879, GSE23597 and GSE73661). We analyzed UC and CD separately in GSE16879 and averaged duplicate baseline biopsies from one patient in GSE23597. We evaluated the vedolizumab arm of GSE73661 separately. Endpoints and sampling times are detailed in Supplementary Methods S9. We averaged probes for each gene, standardized expression within each analysis set and averaged the available gene z scores. Bulk scores therefore describe relative expression within cohorts. Comparators included SIG9, SIG25, OSM [10] and INFLAM6, a mucosal inflammation score comprising S100A8, S100A9, IL1B, CXCL8, LCN2 and REG1A.

We estimated areas under the receiver operating characteristic curve (AUROCs) for adverse outcomes with 95% CIs from 2,000 stratified bootstrap samples. Logistic models included SIG8 and INFLAM6. The pooled infliximab model included stratum fixed effects and within-stratum standardization. We report odds ratios per SD of SIG8.

### External bulk validation

We applied the same scoring method to baseline biopsies from two golimumab trials (PURSUIT-SC and PROgECT) and one ustekinumab trial (UNIFI) in UC. The outcomes were clinical nonresponse at week 6 in PURSUIT-SC, mucosal nonhealing at week 6 in PROgECT and clinical nonremission at week 8 in UNIFI. We also evaluated week-8 mucosal nonhealing in UNIFI.

In post hoc analyses of PURSUIT-SC and UNIFI, we used the active arm as the reference for arm-specific AUROCs and standardized both arms together for comparisons between treatments. Logistic models included SIG8, treatment, their interaction and INFLAM6. We compared the placebo estimate from this model, which assumes a common INFLAM6 slope, with estimates from placebo recipients alone.

In UNIFI, we estimated absolute differences in healing and remission between arms within SIG8 tertiles and across the continuous score distribution (Supplementary Methods S9). We compared SIG8 with 20 random and 20 expression-matched gene sets.

We pooled the three active-arm estimates using DerSimonian–Laird random-effects models for logit AUROCs and adjusted log odds ratios. We assessed heterogeneity with I² and repeated the analysis excluding UNIFI. The pooled estimates summarize associations across different endpoints.

### Incremental discrimination and comparisons between signatures

We compared models containing INFLAM6 alone or INFLAM6 plus SIG8 using repeated patient-level cross-validation. We estimated changes in AUROC and Brier score and applied Holm correction to the three primary likelihood-ratio tests. In PURSUIT-SC, we also assessed whether SIG8 added information beyond the baseline Mayo score. We compared individual scores using paired stratified bootstrap samples. We evaluated the five genes described by Li et al. [11] as an unweighted expression score. Supplementary Methods S9 describes these post hoc analyses.

### Estimation of fibroblast proportions in bulk tissue

We evaluated reference-based deconvolution in samples with known inflammatory fibroblast proportions. We required at least one method to achieve both a Spearman correlation ≥0.80 and a median absolute error ≤10 percentage points before estimating these proportions in clinical biopsies (Supplementary analyses S6 and S9).

### TAURUS response analysis

The prespecified TAURUS analysis included all patients with pretreatment samples and known remission status. We averaged the inflammatory fibroblast proportions across each patient’s pretreatment biopsies, excluding pericytes from the denominator. The primary one-sided Mann–Whitney test assessed whether baseline burden was higher in patients who did not achieve remission with adalimumab. We calculated a 95% CI for the AUROC using 10,000 bootstrap samples.

Sensitivity analyses accounted for inflammation and disease type or excluded patients with fewer than 20 baseline fibroblasts. We compared changes in burden between remission groups and assessed how these related to changes in INFLAM6. Follow-up biopsies were collected 8 weeks to 1.5 years after treatment initiation. These exploratory analyses describe changes accompanying remission.

To avoid variation in AUCell scores with batch composition, we ranked the same genes in every human cohort and recalibrated the threshold in Smillie (Supplementary Methods S9). We estimated the share of each transcript attributable to each cell group and compared patient-level measures from the same biopsies.

### Software

We used Python for all analyses. Supplementary Methods S9 lists the software versions.

## Results

### Calibration against the Smillie fibroblast annotation

Of 24,290 fibroblasts in the Smillie cohort, 2,268 were annotated as inflammatory (Table 1). SIG8 distinguished these cells from other fibroblasts with an AUROC of 0.903. The threshold that maximized Youden’s J (T = 0.108157) yielded a sensitivity of 0.792 and specificity of 0.893 (Fig. 1a,b).

**Figure 1.**
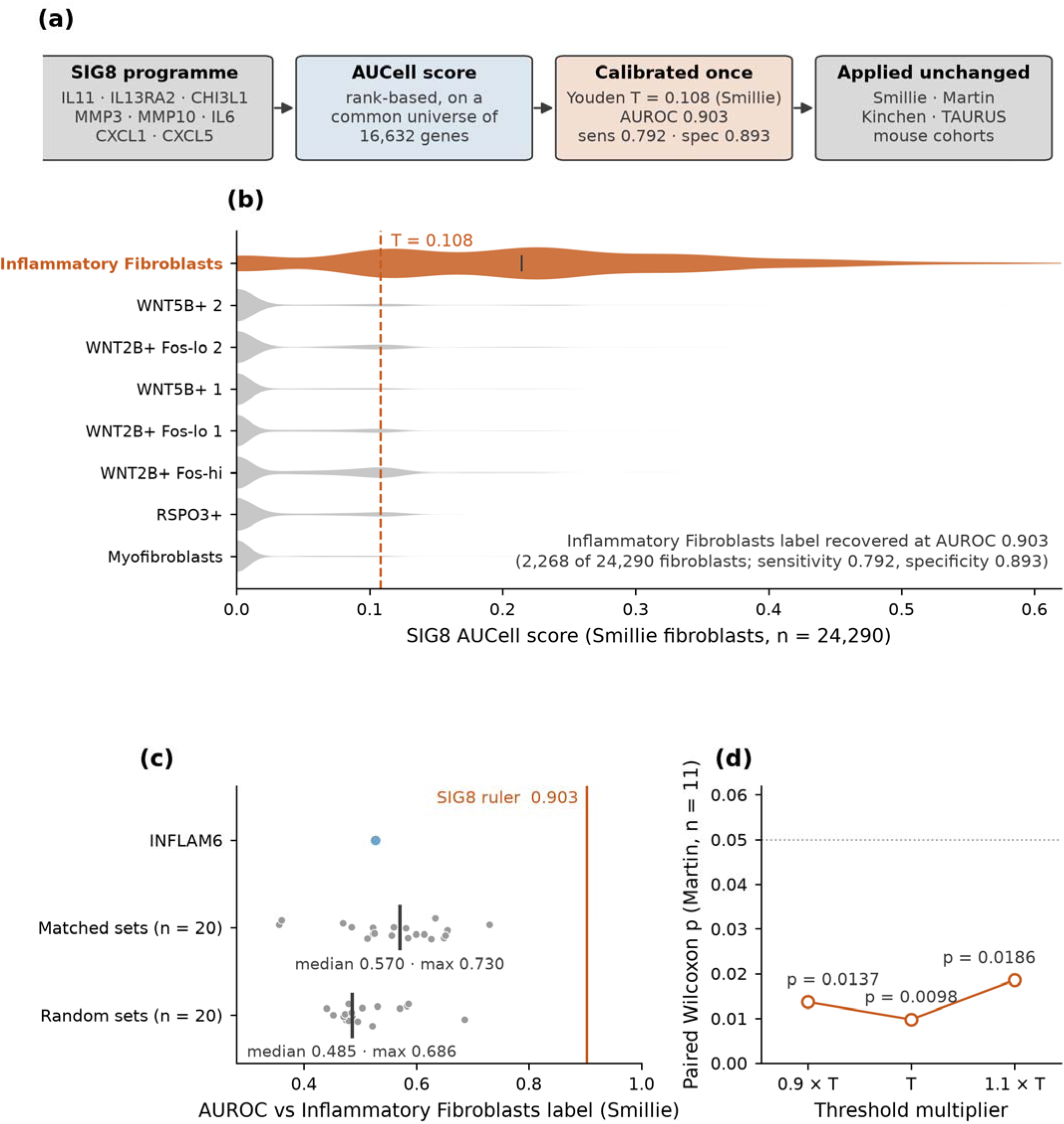
Calibration of the eight-gene signature (SIG8). (a) AUCell scoring and threshold selection in Smillie. (b) Score distributions by fibroblast annotation. Of 24,290 fibroblasts, 2,268 were annotated as inflammatory. At T = 0.108157, sensitivity was 0.792 and specificity was 0.893. (c) Discrimination of the inflammatory annotation by SIG8, 20 random and 20 expression-matched gene sets, and INFLAM6. Five INFLAM6 genes were available for single-cell scoring. (d) Paired Wilcoxon P values for involved versus uninvolved ileum in Martin at 0.9, 1.0 and 1.1 times T (Supplementary Table 4).

SIG8 discriminated the Smillie annotation better than all 40 control sets (maximum AUROC 0.730) and INFLAM6 (0.527, Fig. 1c). With a cluster-based definition, the estimated proportion in Kinchen UC tissue varied from 0.28% to 38.42% across clustering resolutions (Supplementary analyses S10).

### State abundance in the human single-cell cohorts

In 18 patients with UC, inflammatory fibroblasts accounted for a median of 15.2% of fibroblasts in inflamed colon (95% CI, 6.5%–31.7%) and 6.6% in paired noninflamed colon (2.5%–20.7%). The median paired difference was 8.96 percentage points (95% CI, 1.34–17.53, P = 0.0182). In 12 healthy controls, the median was 6.2% (4.4%–9.6%, Fig. 2a and Supplementary Table 4). Compared with controls, the proportion was higher in inflamed tissue (P = 0.040) and similar in noninflamed tissue (P = 0.882). The unpaired three-group comparison gave P = 0.079. Three inflamed biopsies contained only 4, 54 and 72 fibroblasts. All others contained at least 133.

**Figure 2.**
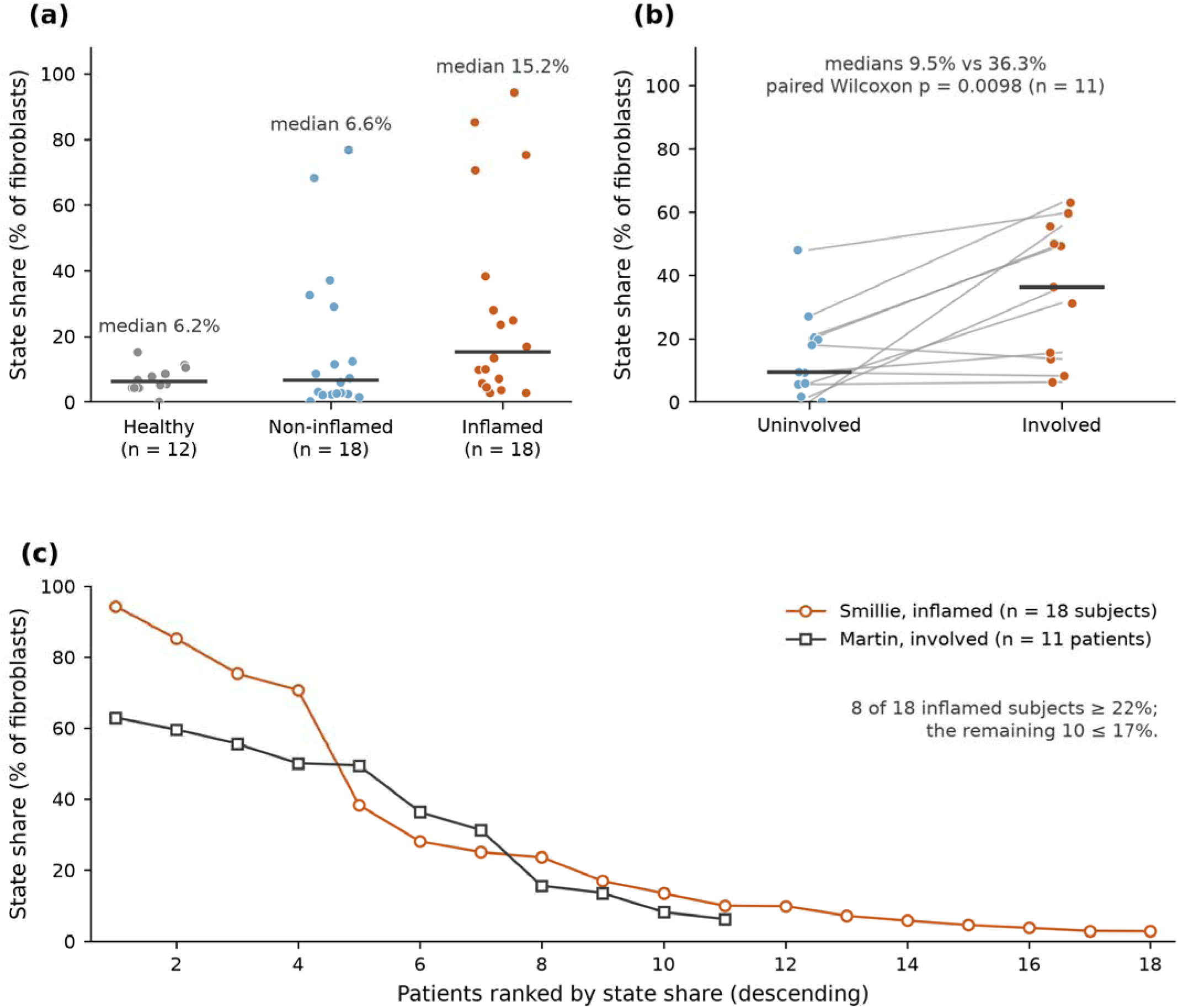
Inflammatory fibroblasts in colon and ileum. (a) Proportion of fibroblasts classified as inflammatory in healthy controls and in paired noninflamed and inflamed UC biopsies from Smillie. (b) Paired ileal biopsies from 11 patients with CD in Martin. Lines connect samples from the same patient. Horizontal bars in a and b indicate medians. (c) Patient-level proportions in inflamed colon and involved ileum, ranked separately within each cohort.

The medians in healthy and noninflamed tissue did not exceed the false-positive rate implied by the calibration specificity (about 11% of non-state fibroblasts). Correcting for misclassification with the Rogan–Gladen estimator gave illustrative medians of 0%, 0% and 6.6% (Supplementary analyses S7). Individual subjects varied widely, from 0% to 15.2% in healthy tissue, 0.2% to 76.8% in noninflamed tissue and 2.8% to 94.4% in inflamed tissue. Two noninflamed samples reached 68.3% and 76.8% on fibroblast denominators of 293 and 988 cells (Fig. 2a; S10).

In the pooled Kinchen libraries, 6.02% of fibroblasts from healthy colon and 48.45% from UC tissue exceeded the threshold (Supplementary Table 4). The corresponding estimates after correction for misclassification were 0% and 55.1% (Supplementary analyses S7).

In 11 patients with CD, median burden was 9.47% in uninvolved ileum and 36.28% in involved ileum (paired P = 0.0098, Fig. 2b). The difference persisted across both alternative thresholds (Fig. 1d) and in a post hoc analysis of nine pairs with at least 20 fibroblasts per sample (P = 0.0391). Burden varied considerably between patients in both cohorts (Fig. 2c).

Joint analysis of Smillie and Martin identified a fibroblast cluster enriched in inflamed or involved tissue in both cohorts. A separate CHI3L1-high cluster was confined to Martin (Supplementary analyses S5).

In mouse colitis, the proportion increased with injury. In one dataset, 47.2% of healthy fibroblasts already exceeded the human threshold, limiting cross-species comparisons (Supplementary analyses S8 and Supplementary Table 2 and Supplementary Table 3).

### Molecular features of in-state fibroblasts

#### Smillie pseudobulk

With the authors’ labels, inflamed tissue showed 1,550 differentially expressed genes relative to healthy tissue in the myeloid compartment and 3,568 in the stromal compartment. Myeloid changes included S100A8 (log₂ fold change +4.60, adjusted P 0.003), S100A9 (+2.00, adjusted P 0.004) and CHI3L1 (+3.79, adjusted P 0.035). Stromal changes included IL13RA2 (+6.33, adjusted P 0.0016), CHI3L1 (+5.15, adjusted P 0.0006) and OSMR (+0.65, adjusted P 0.013). Within the inflammatory fibroblast and inflammatory monocyte labels, inflamed and noninflamed samples did not differ in expression (S10).

In Martin, five patients contributed both inflammatory and other fibroblasts after exclusion of mural cells from the comparison group. Five genes differed between groups. Three belonged to SIG8. The other two were MMP1 (log₂ fold change 3.325, adjusted P 1.2 × 10⁻⁴) and CXCL6 (log₂ fold change 1.635, adjusted P 1.5 × 10⁻⁵) (Supplementary Fig. S2b; S10). Without the correction (six patients), 99 genes reached significance (34 up, 65 down), 95 of them outside the program. MMP1 again ranked first among up-regulated genes (log₂ fold change 3.67, adjusted P 3.4 × 10⁻⁴), and the down-regulated set included the mural markers NDUFA4L2 and COX4I2 (Supplementary analyses S3).

Pathway activities were computed with program genes removed from every footprint. In-state fibroblasts had higher PROGENy NF-κB (+2.095) and TNFα (+2.097) activity and lower TGFβ activity (−1.376), each in the same direction in all six donors (P = 0.031). With program genes retained, the values were +2.457, +2.487 and −1.073. PI3K activity was lower (−0.705, P = 0.0625), and DoRothEA AHR (−0.92) and ARNT (−1.25) activities were lower in all donors (P = 0.031) (S3).

In Smillie, the inferred IL11–IL11RA interaction was detected only in inflamed tissue. OSM–OSMR ranked weakly in UC and was undetected in healthy colon. None of the selected interactions was detected in Martin (Supplementary Fig. S2a and Supplementary analyses S2).

#### GIMATS module

In Martin involved samples, per-patient burden was not detectably correlated with the reconstructed GIMATS module (Spearman r = 0.418, P = 0.201, n = 11; Supplementary Fig. S3). Correlations with broad compartment shares were r = 0.19 for plasma cells, 0.03 for myeloid cells and −0.18 for T cells (Supplementary analyses S4).

#### Bulk SIG8 and short-term outcomes in the discovery cohorts

Neither deconvolution method met both accuracy criteria. Damped weighted least squares (DWLS) ranked samples well (ρ = 0.836), but its median absolute error was 12.5 percentage points. Nonnegative least squares (NNLS) had a median error of 60.2 points (Supplementary analyses S6).

We selected SIG8 on the basis of its performance in four infliximab cohorts, three from the same center (Table 1). The AUROC for nonresponse ranged from 0.744 in GSE23597 to 0.945 in the UC stratum of GSE16879 (Fig. 3a). Among 138 patients across five strata, the pooled AUROC was 0.826 (95% CI, 0.752–0.892) for SIG8, 0.824 for SIG9, 0.783 for SIG25, 0.772 for OSM and 0.769 for INFLAM6 (Fig. 3b). Selection in these cohorts may have inflated the apparent discrimination of SIG8.

**Figure 3.**
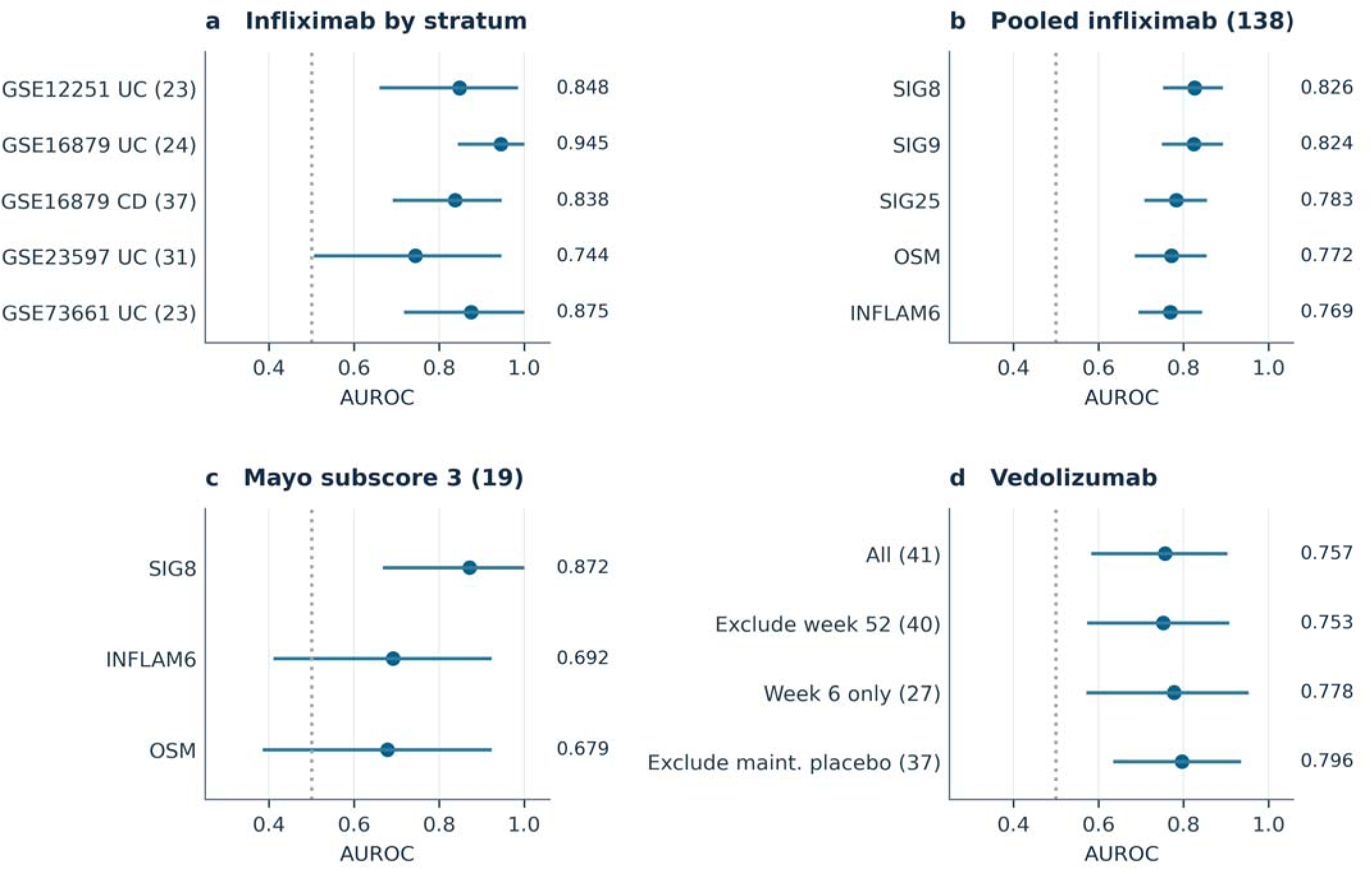
Discrimination of nonresponse in the discovery cohorts. (a) SIG8 by infliximab stratum. (b) Five candidate scores in 138 infliximab recipients. (c) Infliximab recipients in GSE73661 with a baseline Mayo endoscopic subscore of 3. (d) Vedolizumab recipients by timing of endoscopy and maintenance treatment. Parentheses give patient counts. Points and lines indicate AUROCs and 95% bootstrap CIs. Panels c and d are exploratory.

We found no duplicate arrays between GSE12251 and GSE16879 (maximum correlation 0.966). A platform difference precluded an equivalent comparison with GSE73661.

After adjustment for INFLAM6 and stratum, the odds ratio for nonresponse per SD of SIG8 was 6.10 (95% CI, 2.27–16.37, P = 0.00033). The corresponding estimate for INFLAM6 was 1.32 (P = 0.53). The scores were correlated (r = 0.79). Adding SIG8 increased the apparent AUROC from 0.840 to 0.871. The cross-validated difference was 0.032 (95% CI, −0.012 to 0.099, Fig. 4b). Omitting one stratum at a time yielded odds ratios of 5.06–7.51 for SIG8 (all P ≤ 0.00375). In GSE73661, adjustment for the Mayo endoscopic subscore yielded odds ratios of 5.61 (1.32–23.82) for infliximab and 3.23 (1.12–9.33) for vedolizumab (Supplementary Table 1). Among 19 infliximab recipients with a subscore of 3, the AUROC was 0.872 for SIG8, 0.692 for INFLAM6 and 0.679 for OSM (Fig. 3c).

**Figure 4.**
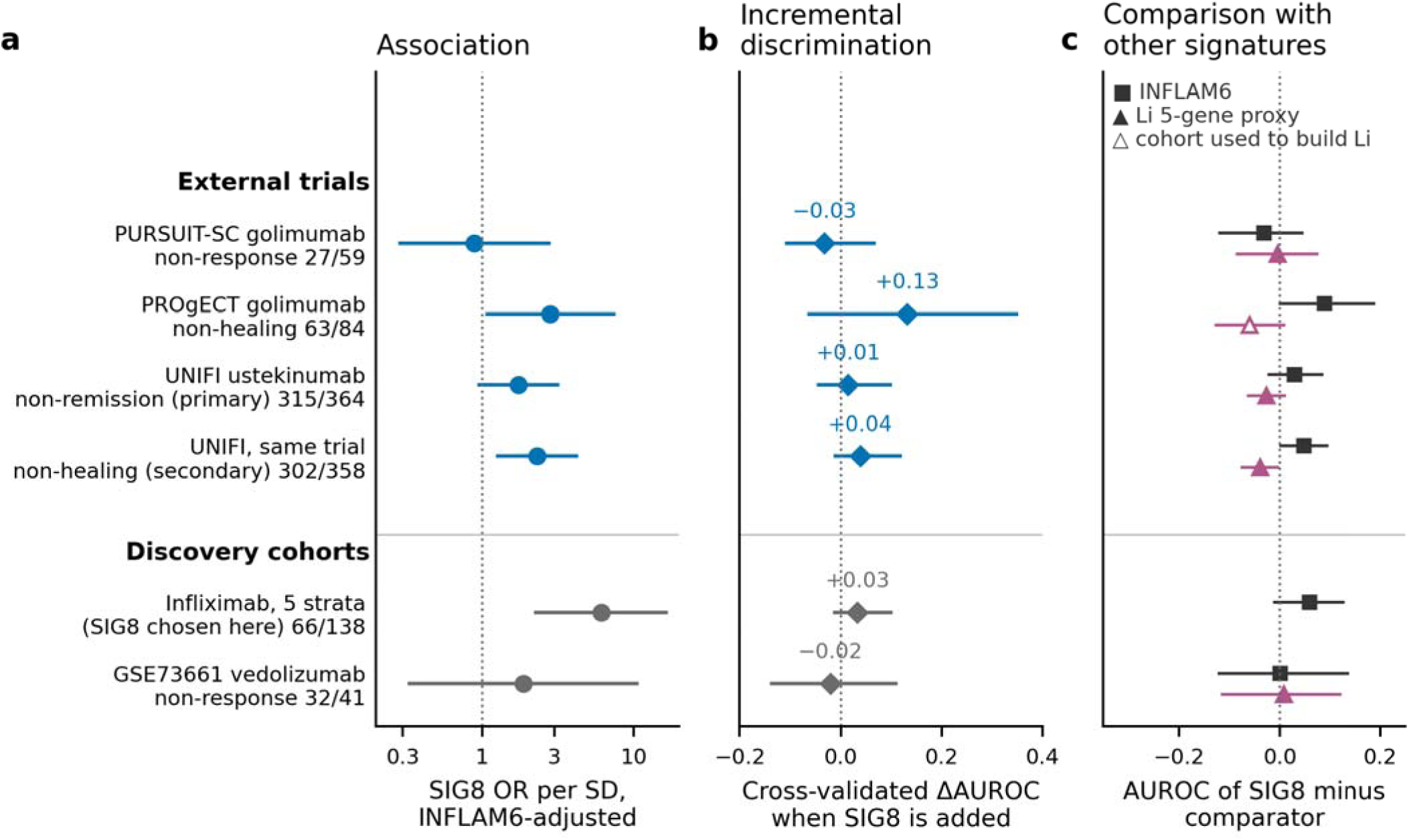
Association with adverse outcomes and incremental discrimination. The two UNIFI endpoints come from the same trial. Counts indicate patients with the specified outcome divided by patients assessed. (a) Odds ratios per SD of SIG8 adjusted for INFLAM6, with Wald 95% CIs. The pooled infliximab model includes stratum fixed effects. (b) Change in cross-validated AUROC after adding SIG8 to INFLAM6. Intervals are based on 1,000 patient bootstrap samples. (c) Paired AUROC differences comparing SIG8 with INFLAM6 (squares) or the unweighted Li five-gene score (triangles). The open triangle marks a cohort used to derive the Li classifier. Positive differences favor SIG8. The incremental and paired comparisons were post hoc.

#### Vedolizumab arm

The same scores were applied to baseline biopsies from the vedolizumab arm of GSE73661 (n = 41; 9 responders). Response was taken from the first post-baseline endoscopy, at week 6 for 27 patients, week 12 for 13 and week 52 for 1. SIG8 discriminated nonresponse with an AUROC of 0.757 [0.583–0.903], similar to INFLAM6 (0.757), OSM (0.774) and SIG9 (0.764) (Fig. 3d). After adjustment for INFLAM6, the odds ratio for SIG8 was 1.87 per SD [0.33–10.51] (P = 0.48; Fig. 4a). The AUROC was 0.753 [0.573–0.907] after the week-52 label was excluded (n = 40) and 0.778 [0.571–0.952] with week-6 labels only (n = 27). In a post hoc analysis that excluded four patients whose maintenance phase was labeled placebo (n = 37), the SIG8 AUROC was 0.796 [0.634–0.935].

#### SIG8 expression and outcomes in three external trials

The three trial-specific AUROCs ranged from 0.635 to 0.672, compared with 0.826 in the pooled discovery sample. The trials differed in treatment and endpoint (Supplementary Fig. S5; Table 1). In PURSUIT-SC (golimumab; n = 59), the SIG8 AUROC for week-6 nonresponse was 0.635 [0.488–0.774]. In PROgECT (golimumab; n = 84), the AUROC for week-6 nonhealing was 0.655 [0.527–0.769], and the INFLAM6-adjusted odds ratio was 2.83 per SD [1.08–7.37] (P = 0.034). For PROgECT remission, which rested on 11 remitters, the AUROC was 0.606 (adjusted OR 1.96, P = 0.25; S10). In UNIFI (ustekinumab; n = 364, 358 with a mucosal-healing label), the AUROC was 0.672 [0.590–0.747] for week-8 nonremission (adjusted OR 1.74 [0.96–3.16], P = 0.068) and 0.698 [0.628–0.764] for nonhealing (adjusted OR 2.31 [1.27–4.19], P = 0.0058) (Supplementary Fig. S5; Fig. 4a).

Pooling the three drug-arm cohorts by random-effects meta-analysis gave an AUROC of 0.662 [0.599–0.719] (I² = 0%), or 0.647 [0.547–0.736] without UNIFI. The pooled adjusted odds ratio was 1.73 [1.03–2.91] (P = 0.038; I² = 15%). UNIFI contributed 364 of the 507 patients, and without it the pooled adjusted odds ratio was 1.65 [0.53–5.11] (I² = 57%). In PURSUIT-SC, the adjustment could not separate the two scores: SIG8 and INFLAM6 were correlated at r = 0.877 (variance inflation factor 4.3), and neither was significant in the mutually adjusted model (SIG8 OR 0.89 [0.29–2.76], P = 0.84; INFLAM6 OR 2.33, P = 0.19; Fig. 4a).

#### Incremental discrimination beyond inflammation (post hoc)

Adding SIG8 to INFLAM6 changed the cross-validated AUROC by −0.032 in PURSUIT-SC (95% CI, −0.107 to 0.066) and by 0.131 in PROgECT (−0.063 to 0.348). In UNIFI the differences were 0.014 (−0.044 to 0.098) for nonremission and 0.039 (−0.011 to 0.117) for nonhealing (Fig. 4b). All four intervals included zero. In PROgECT, where INFLAM6 alone had a cross-validated AUROC of 0.485, the interval also included a substantial gain. Brier scores changed by less than 0.01. Holm-adjusted P values for the three primary likelihood-ratio tests were 0.84, 0.083 and 0.12, respectively.

When the two scores were evaluated separately in the same patients, the AUROC of SIG8 exceeded that of INFLAM6 by 0.046 (0.001 to 0.092) for UNIFI nonhealing and by 0.028 (−0.023 to 0.082) for nonremission; it was 0.032 lower in PURSUIT-SC (−0.120 to 0.043) and 0.087 higher in PROgECT (−0.00004 to 0.187) (Fig. 4c). In PURSUIT-SC, adding SIG8 to the baseline total Mayo score gave an odds ratio of 1.58 per SD (0.86 to 2.91; likelihood-ratio P = 0.126) and a cross-validated change in AUROC of 0.037 (−0.083 to 0.256) (Supplementary Table 5).

The five genes of the IL11+ fibroblast signature of Li et al. [11], scored as an unweighted set, correlated with SIG8 at r = 0.84–0.95 across cohorts, although the two sets share only IL11 and IL13RA2. In cohorts independent of the Li derivation set, the five-gene set discriminated at least as well as SIG8: 0.738 against 0.698 for UNIFI nonhealing (difference 0.040 in favor of the five-gene set, 95% CI 0.005 to 0.076), 0.700 against 0.672 for UNIFI nonremission and 0.641 against 0.635 in PURSUIT-SC (Fig. 4c). This comparison used a gene-set proxy, not the published classifier.

#### Post hoc placebo comparisons and treatment interactions

Only 14 of 186 placebo recipients in UNIFI achieved clinical remission at week 8. For nonremission, the placebo-arm AUROC was 0.620. The odds ratio per SD of SIG8 was 1.64 (95% CI, 0.92–2.93) without adjustment, 1.52 (0.74–3.11) with a common INFLAM6 coefficient across arms and 1.44 (0.52–3.97) with adjustment within the placebo arm (Fig. 5f). The interaction odds ratio was 1.14 (0.59–2.22, P = 0.70, Fig. 5e).

**Figure 5.**
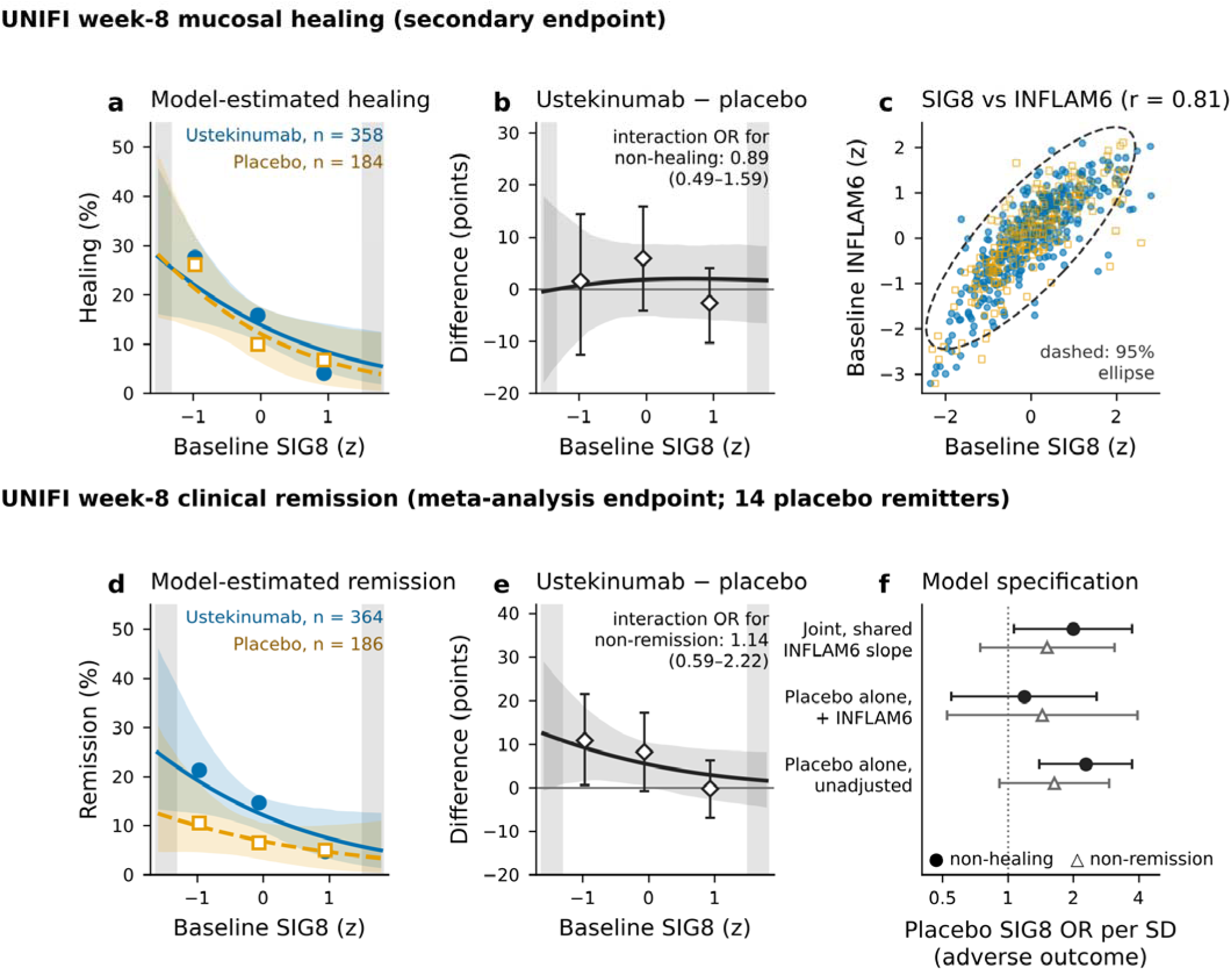
Week-8 outcomes by baseline SIG8 in UNIFI. (a, d) Estimated probabilities of healing and clinical remission by treatment arm. Points show observed rates by tertile. (b, e) Absolute differences in percentage points (ustekinumab minus placebo). Diamonds and bars show tertile estimates and 95% CIs. Curves and bands show standardized estimates and pointwise 95% bootstrap CIs. Interaction odds ratios refer to nonhealing and nonremission. (c) Baseline SIG8 and INFLAM6 with the 95% data ellipse. Gray vertical bands in a, b, d and e indicate values at which at least half the modeled score pairs fell outside this ellipse. (f) Placebo-arm odds ratios per SD of SIG8 for adverse outcomes, estimated with a shared INFLAM6 coefficient or in placebo recipients alone with or without adjustment. These analyses were post hoc.

For week-8 mucosal nonhealing, a secondary endpoint, the AUROC was 0.698 in each arm (184 placebo and 358 ustekinumab recipients with outcome data; Supplementary Fig. S5). In the placebo arm, SIG8 was associated with nonhealing (unadjusted odds ratio per SD 2.29 [1.40–3.74], P < 0.001). In the interaction model, which shares the INFLAM6 coefficient between arms, the placebo-arm odds ratio was 2.00 [1.07–3.73] (P = 0.030); after adjustment for INFLAM6 within the placebo arm alone, it was 1.19 [0.55–2.56] (P = 0.66) (Fig. 5f). INFLAM6 itself discriminated nonhealing in the placebo arm with an AUROC of 0.730. The interaction odds ratio was 0.89 [0.49–1.59] (P = 0.68; Fig. 5b). In the PURSUIT-SC placebo arm (28 patients, 17 nonresponse events), the AUROC was 0.529 (INFLAM6-adjusted OR 0.60 [0.17–2.11], P = 0.43; interaction P = 0.245). PROgECT had no placebo arm.

Week-8 healing rates declined across increasing SIG8 tertiles in both arms (Fig. 5a). Among ustekinumab recipients, 32 of 116 patients (27.6%) in the lowest tertile and 5 of 122 (4.1%) in the highest tertile achieved healing. The corresponding proportions on placebo were 17 of 65 (26.2%) and 4 of 59 (6.8%). The risk difference between treatments was 4.1 percentage points greater in the lowest than in the highest tertile (95% CI, −10.9 to 18.3, Fig. 5b and Supplementary analyses S12).

The absolute difference in clinical remission rates between ustekinumab and placebo was 10.8 percentage points in the lowest SIG8 tertile, 8.2 in the middle tertile and −0.3 in the highest tertile (Fig. 5d,e). The contrast between the lowest and highest tertiles was imprecise (11.0 percentage points, 95% CI, −1.5 to 22.9, Supplementary analyses S12).

Across the modeled SIG8 range, the estimated treatment difference varied from −0.5 to 1.9 percentage points for healing and from 1.6 to 12.5 points for remission (Fig. 5b,e). SIG8 and INFLAM6 were strongly correlated (r = 0.81, Fig. 5c). At either extreme of SIG8, 62%–66% of modeled score pairs lay outside the 95% data ellipse. Estimates at those extremes therefore relied on extrapolation. Omitting INFLAM6 yielded similar estimates.

For nonhealing, SIG8 discriminated outcomes better than all 40 control gene sets in both UNIFI arms (Supplementary analyses S12).

#### Inflammatory fibroblasts before and after adalimumab treatment in TAURUS

Of the 41 individuals in the TAURUS dataset, 36 had pretreatment biopsies and known remission status. Ten of 16 patients with CD and 6 of 20 with UC achieved remission. Paired whole-biopsy profiles were available for 34 patients and paired fibroblast fractions for 33 (Supplementary Fig. S4).

In TAURUS, SIG8 distinguished the 1,597 fibroblasts annotated as activated (THY1+ FAP+ PDPN+) from the other 71,725 fibroblasts with an AUROC of 0.845. At the Smillie threshold, sensitivity was 0.690 and specificity was 0.820. The AUROC for each of the seven other subtypes was 0.648 or lower (Supplementary Fig. S6).

Fibroblasts accounted for a mean of 41% of captured IL11 transcripts and 34% of IL13RA2 transcripts across patients. Nonileal epithelial cells contributed 38% and 23%, respectively, and other stromal cells contributed 36% of IL13RA2. Fibroblasts accounted for 79% each of CHI3L1 and MMP3, myeloid cells for 49% of MMP10, and nonileal epithelial cells for 53% of CXCL1 and 59% of CXCL5. For IL6, the mean shares were 32% in cells annotated as B cells, 18% in pericytes and 16% in fibroblasts (Fig. 6a,b and Supplementary Table 7).

**Figure 6.**
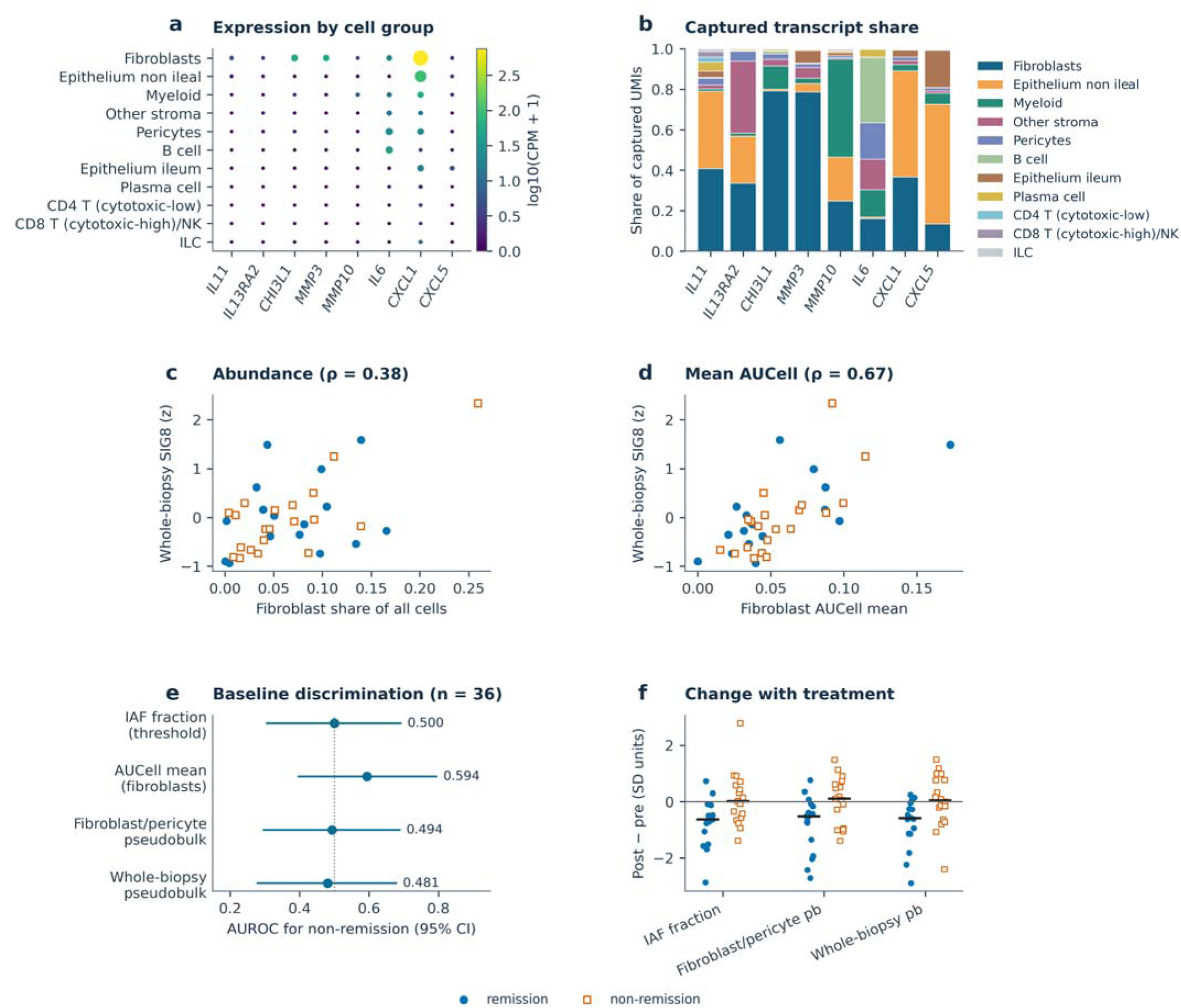
Cellular sources of SIG8 and outcomes in TAURUS. (a) Median expression within cell groups on a log₁₀(counts per million + 1) scale. Dot size represents the median proportion of cells with detectable expression. (b) Mean share of captured transcripts by cell group across patients with detectable expression of each gene (34–36 patients). (c, d) Whole-biopsy SIG8 versus the proportion of all cells that were fibroblasts and the mean fibroblast AUCell score, respectively. (e) Baseline AUROCs for nonremission in 36 patients with 95% bootstrap CIs. (f) Within-patient changes divided by the SD of changes for each measure. Bars indicate medians. Paired data were available for 33 patients for the inflammatory fibroblast (IAF) fraction and 34 for each pseudobulk (pb) measure. Circles denote remission and squares nonremission.

Across the 36 patients, whole-biopsy SIG8 correlated with the fraction of all cells classified as fibroblasts (Spearman ρ = 0.38) and the exploratory mean fibroblast AUCell score (ρ = 0.67, 95% CI 0.42–0.81) (Fig. 6c,d). Correlations with inflammatory fibroblast burden and fibroblast/pericyte pseudobulk SIG8 were 0.72 (0.49–0.84) and 0.88 (0.72–0.95), respectively (Supplementary Table 6).

Before adalimumab treatment, the median proportion of inflammatory fibroblasts was 22.83% among the 16 patients who achieved remission and 21.95% among the 20 who did not (one-sided P = 0.506, two-sided P = 1.0, Supplementary Table 4). The AUROC for nonremission was 0.500 (95% CI, 0.306–0.691, Fig. 6e). With 36 patients, power was approximately 80% for an AUROC of 0.73–0.74 and 29%–67% for AUROCs of 0.61–0.70. Batchwise scoring yielded an AUROC of 0.4875 (95% CI, 0.291–0.682, Supplementary Methods S9).

Results were similar across the alternative thresholds (AUROCs 0.500–0.516), after adjustment for inflammation or disease type and after restriction to patients with at least 20 baseline fibroblasts (n = 34, AUROC 0.4877). In a post hoc analysis restricted to inflamed samples, the AUROC was 0.503 (n = 35, Supplementary analyses S1).

The AUROC was 0.494 for fibroblast and pericyte pseudobulk SIG8 and 0.481 for whole-biopsy SIG8 (Supplementary Fig. S1a). The exploratory mean fibroblast AUCell score yielded an AUROC of 0.594 (95% CI, 0.397–0.794, Fig. 6e). Subtracting this AUROC from that of the prespecified inflammatory fibroblast fraction gave a paired difference of −0.094 (95% CI, −0.238 to 0.034, Supplementary Table 6).

Burden correlated with annotated inflammation before treatment (ρ = 0.439, n = 36) and at follow-up (ρ = 0.587, n = 33). Site-specific estimates are reported in Supplementary analyses S1.

#### Change with remission

After treatment, burden fell in remitters (median change −11.6 percentage points) and changed little in nonremitters (+0.1 points; between-group Mann–Whitney P = 0.012; AUROC 0.759; Fig. 6f). Within-group paired tests gave P = 0.0043 in remitters and P = 1.0 in nonremitters (33 patients with paired samples). Post-treatment biopsies were taken 8 weeks to 1.5 years after the start of treatment. In the same patients, the change in single-cell INFLAM6 discriminated remission with an AUROC of 0.830 (between-group P = 0.0014). The paired difference between the fraction change and the single-cell INFLAM6 change was −0.070 (95% CI −0.281 to +0.137). Against the whole-biopsy pseudobulk INFLAM6 change (AUROC 0.915 on the shared patient set), the difference was −0.156 (95% CI −0.319 to −0.004).

Of 39 eligible cell states, 38 could be tested and six showed changes associated with remission after adjustment for multiple comparisons. The largest AUROC was observed for colonic goblet cells (0.938). Its advantage over whole-biopsy INFLAM6 was uncertain (95% CI for the difference −0.109 to 0.154, Supplementary Fig. S1b).

## Discussion

In UNIFI, the proportion of patients with mucosal healing fell from 28% to 4% across tertiles of baseline SIG8 expression among ustekinumab recipients and from 26% to 7% among placebo recipients. The similar gradients in the two arms help explain why an association with outcome among treated patients provided little guidance about who benefited more from ustekinumab.

The strength of the placebo association depended on how we accounted for inflammation. The odds ratio for nonhealing fell from 2.29 to 1.19 after adjustment for INFLAM6 within the placebo arm. A model assuming a common association between INFLAM6 and nonhealing across both arms yielded an intermediate estimate of 2.00. With only 27 healing events on placebo and a correlation of 0.81 between scores, the data provided limited information about their separate contributions.

The interaction estimates leave room for clinically important differences in benefit. Healing rates were similar overall in the UNIFI biopsy subset (15.6% with ustekinumab and 14.7% with placebo). For clinical remission, the estimated treatment difference was larger in the lowest SIG8 tertile, but only 14 placebo recipients achieved remission. Both comparisons were post hoc. Mucosal healing was a secondary endpoint in our analysis.

The five-gene set reported by Li et al. [11] shares only IL11 and IL13RA2 with SIG8, yet the two scores were closely correlated across cohorts. In UNIFI, the five-gene proxy discriminated mucosal nonhealing at least as well as SIG8. These findings suggest that several signatures capture a shared stromal and inflammatory response. They may help explain why an association with poor outcome recurs across treatments while the gain over an inflammation score varies across cohorts. We did not evaluate the original Li classifier.

The cellular origin of the biopsy signal varied by gene. Fibroblasts accounted for most MMP3 transcripts, whereas nonileal epithelial cells accounted for most CXCL5 transcripts. Whole-biopsy SIG8 and the inflammatory fibroblast fraction shared the same genes and biopsies, so their correlation alone cannot identify which cells account for the association with outcome. Cell recovery and RNA content also influence transcript counts. Among IL6-positive cells, 1,416 of 2,239 B cells (63%) and 766 of 1,489 fibroblasts (51%) had a single IL6 unique molecular identifier. These single counts represented 34.5% of all 4,102 IL6 counts in B cells. Although most IL6-positive B cells expressed B-cell markers, ambient RNA and undetected doublets remain possible explanations for some of the signal.

The proportion of fibroblasts classified as inflammatory depended heavily on how the cells were grouped. In the same dataset, changing the clustering resolution alone yielded estimates ranging from 0.3% to 38%. We therefore used the threshold derived in Smillie throughout the single-cell analyses. In TAURUS, the score distinguished the independently annotated activated fibroblast subtype from other fibroblasts (AUROC 0.845). Absolute proportions still warrant caution. The false-positive rate was approximately 11% in the calibration cohort, and the populations included in the fibroblast denominator varied across studies. Comparisons require the same threshold and gene universe in both groups (Supplementary Discussion, S11).

Despite this agreement with the TAURUS annotation, the proportion of inflammatory fibroblasts before adalimumab treatment was nearly identical in patients who subsequently achieved remission and those who did not. With 36 patients, the confidence interval around the AUROC of 0.500 extended from 0.306 to 0.691. We could therefore have missed an association of the magnitude observed in the bulk cohorts. Aggregating expression across fibroblasts and pericytes (AUROC 0.494) or the entire biopsy (0.481) did little to improve discrimination. The baseline inflammation score provided by the TAURUS investigators also performed poorly (0.431).

The association across biologic classes has precedents. West et al. linked high mucosal OSM expression to anti-TNF failure [10], and Friedrich et al. described a fibroblast-rich pathotype in patients with refractory disease [9]. Mucosal OSM expression was subsequently associated with primary nonresponse to vedolizumab [14]. A rectal gene signature of disease severity in children with ulcerative colitis was also associated with outcomes after corticosteroid treatment in children and after anti-TNF or anti-integrin therapy in adults [15]. In PROgECT, the signature studied by Telesco et al. discriminated week-6 mucosal healing (AUROC 0.688), although the associations with clinical response and remission did not reach statistical significance [16]. In the same cohort, higher SIG8 expression was associated with nonhealing after adjustment for INFLAM6 (OR 2.83, P = 0.034).

In the 11 patients studied by Martin et al. [8], the correlation between inflammatory fibroblast abundance and the GIMATS module was 0.42 (P = 0.20). The small sample leaves the extent of overlap uncertain (Supplementary analyses S4).

In paired TAURUS biopsies, the proportion of inflammatory fibroblasts fell in patients who achieved remission. Among patients with both measurements, the change in whole-biopsy INFLAM6 expression discriminated remission better than the change in fibroblast proportion (AUROCs 0.915 and 0.759, respectively, paired difference −0.156, 95% CI, −0.319 to −0.004). The corresponding comparison with INFLAM6 expression in fibroblasts alone was inconclusive (AUROC 0.830, paired difference −0.070, 95% CI, −0.281 to 0.137). Changes in epithelial and immune populations also accompanied remission (Supplementary analyses S1).

One potential use of bulk SIG8 is to balance trial arms for the likelihood of healing at enrollment [17]. Baseline disease activity, serum albumin, and prior biologic exposure already help explain variation in placebo outcomes in ulcerative colitis [18]. Only PURSUIT-SC deposited a baseline clinical severity measure. In its 59 patients, SIG8 added little to the total Mayo score (odds ratio 1.58 per SD, 95% CI 0.86–2.91), and the other trials lacked the information to test this.

Trials of agents targeting OSM, OSMRβ, IL-11, or IL-1 have largely enrolled unselected patients [19–26]. Our data cannot establish whether selecting patients on the basis of fibroblast abundance would alter the results of those trials. Biopsy-based studies in rheumatoid arthritis and a biomarker-stratified trial in Crohn’s disease provide examples of how to address this question [27–30]. In a head-to-head trial, a clinical decision support tool for vedolizumab discriminated histoendoscopic improvement among patients receiving vedolizumab but performed poorly among those receiving adalimumab [31].

Several limitations affect the interpretation of the single-cell findings. AUCell scores depend on sequencing depth and the genes available for ranking. We ranked missing genes last (2095 of 16,632 genes in TAURUS) and did not downsample to a common depth. The processed data did not permit correction for ambient RNA from inflamed epithelium or neutrophils. Some biopsies contained few fibroblasts, and we did not estimate patient-level uncertainty in the calibration threshold, compare alternative scoring methods, or validate the classification by protein or spatial assays.

Tissue sampling also differed across studies. Kinchen pooled donors and enriched for stromal cells. Martin included surgical resections from patients with refractory disease, lacked healthy controls, and contributed only 5 to 6 patients to the differential expression analyses. In TAURUS, we could not verify that paired biopsies came from the same segment or lesion type. Thomas et al. reported follow-up intervals of 8 weeks to 1.5 years [13]. Individual biopsy dates were unavailable, so we could not determine whether changes in fibroblast abundance preceded remission.

Three discovery cohorts came from one center, and overlap between patients could not be excluded. External validation was confined to UC. Outcomes differed across trials, and UNIFI contributed 364 of 507 treated patients. Excluding UNIFI widened the confidence interval for the pooled adjusted odds ratio to 0.53–5.11. INFLAM6 may incompletely capture disease severity. Correlation between the scores limited the support for modeled treatment differences at extreme SIG8 values.

Higher mucosal SIG8 expression was associated with poorer short-term outcomes in UC, including nonhealing on placebo. In all three external trials, confidence intervals for the gain in discrimination beyond INFLAM6 included zero. These findings do not support using SIG8 to select patients for ustekinumab.

## Data and Code Availability

Single-cell data are available through the Single Cell Portal (SCP259), GEO (GSE134809, GSE114374, GSE282122) and Zenodo (doi:10.5281/zenodo. 14007626). Bulk data are available through GEO (GSE12251, GSE16879, GSE23597, GSE73661, GSE92415, GSE212849 and GSE206285), as are mouse data (GSE172261 and GSE148794). The archived SIG8 scoring code, calibration and analysis plans are available at https://doi.org/10.5281/zenodo.24543024. The project repository is https://github.com/juehua2009/immune-endotypes-portfolio.

## Author Contributions

JY, HJW and XH conceived the study. JY and HJW developed the methodology, performed the software implementation and formal analysis, and drafted the manuscript. BF, CZ, ML, YnL, YL and XL collected and summarized online data. HJW and XH secured funding and revised the manuscript. All authors read and approved the final version of the manuscript.

## Use of AI tools

The authors used Claude (Anthropic) for programming, analysis support and editing, and ChatGPT (OpenAI) for editing, consistency checks and figure preparation. The authors are responsible for the analyses and interpretation.

## Acknowledgements

We thank the authors of the source studies for making their data public

