## Supplementary Figures for "Prognostic and Predictive Value of an Inflammatory Fibroblast Gene Signature in Inflammatory Bowel Disease"

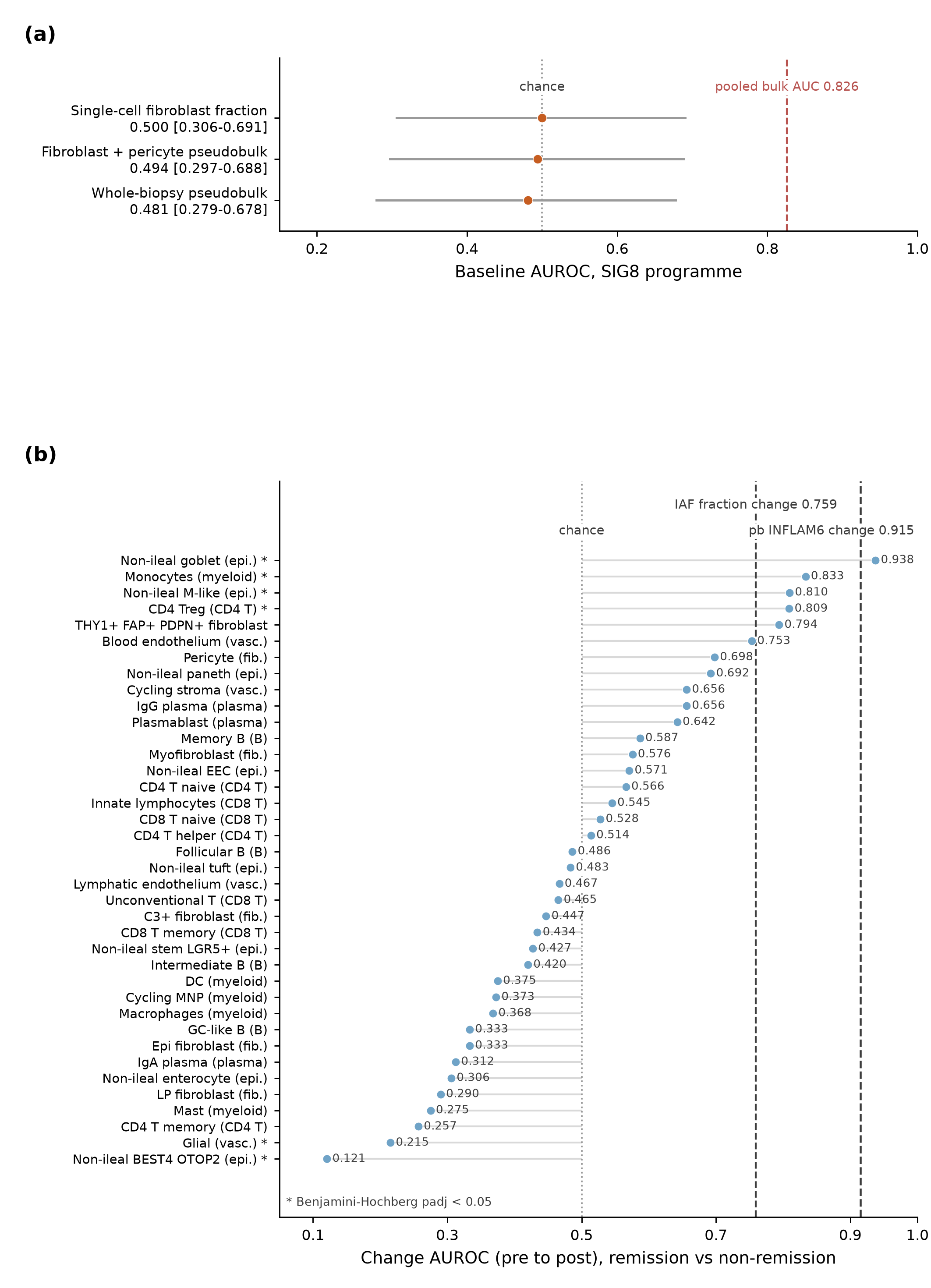

**Supplementary Figure S1.** Baseline measures and changes during adalimumab treatment in TAURUS. (a) AUROCs for nonremission using the inflammatory fibroblast fraction, fibroblast and pericyte pseudobulk SIG8 and whole-biopsy SIG8. The reference AUROC of 0.826 comes from the pooled infliximab discovery cohorts. (b) Changes in 38 evaluable cell states. Of 39 eligible states, one innate lymphocyte population had no testable variation. The plotted innate lymphocytes belong to the CD8 T-cell compartment. Reference values for whole-biopsy INFLAM6 (0.915) and the inflammatory fibroblast fraction (0.759) use the 33 patients with both measures. Asterisks indicate Benjamini–Hochberg adjusted P < 0.05.

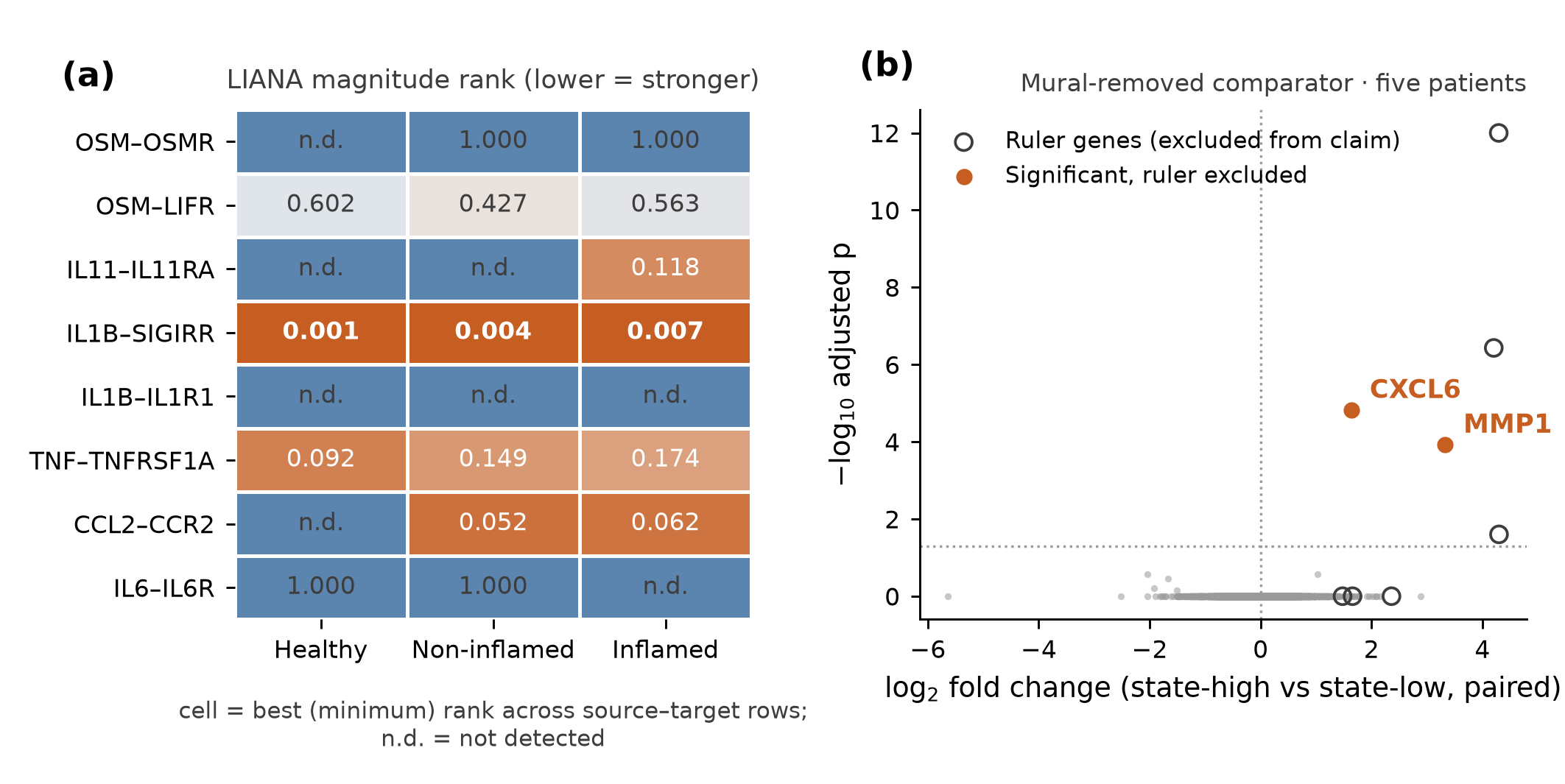

**Supplementary Figure S2.** Ligand–receptor expression and fibroblast differential expression. (a) Minimum LIANA magnitude rank across source–target pairs in Smillie. Lower ranks indicate stronger inferred interactions. n.d., not detected. (b) Paired comparison of inflammatory and other fibroblasts after removal of mural cells in Martin (five patients). MMP1 and CXCL6 were the two significant genes outside SIG8.

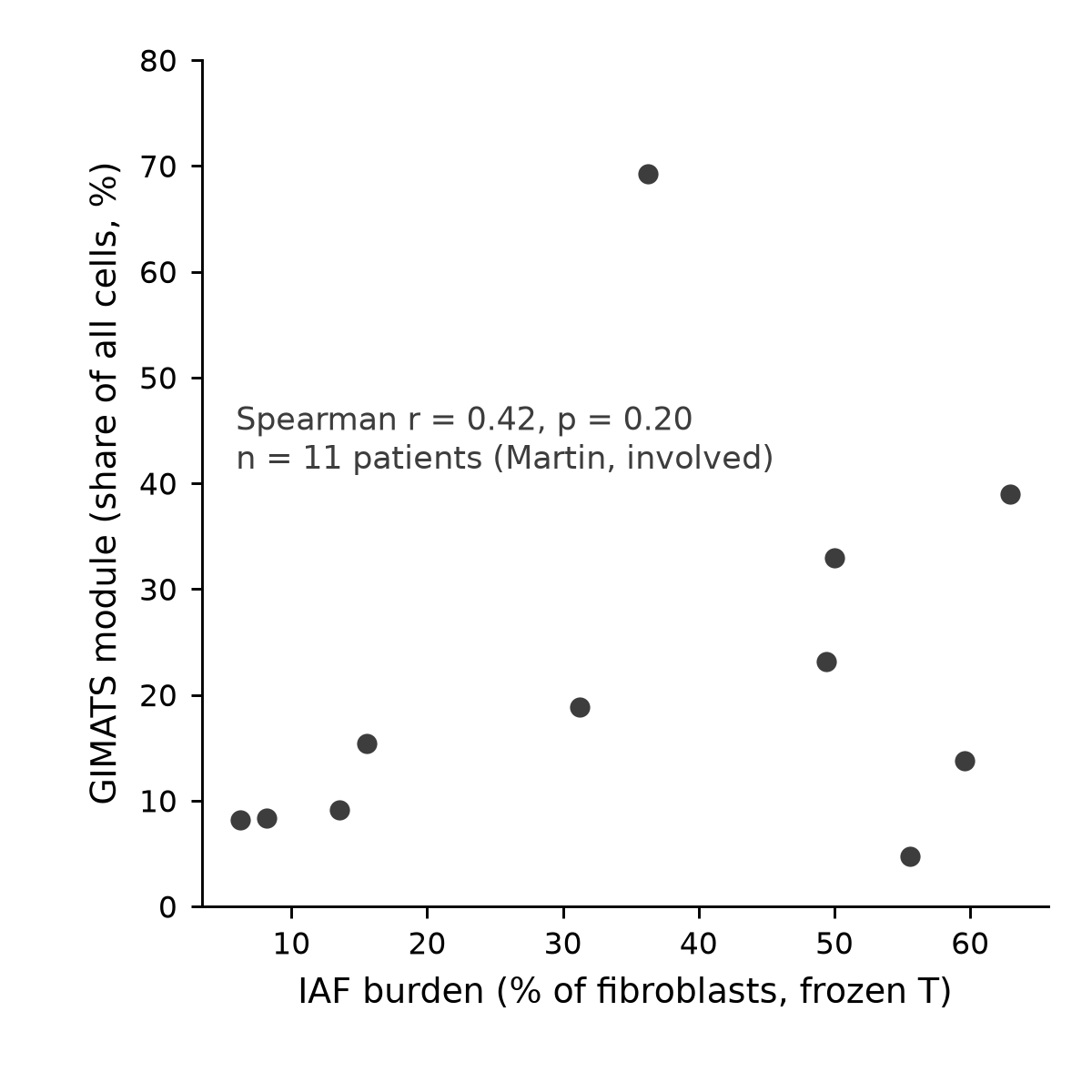

**Supplementary Figure S3.** Inflammatory fibroblast burden and the reconstructed GIMATS module in involved ileum. Each point represents one of 11 patients in Martin (Spearman ρ = 0.42, P = 0.20).

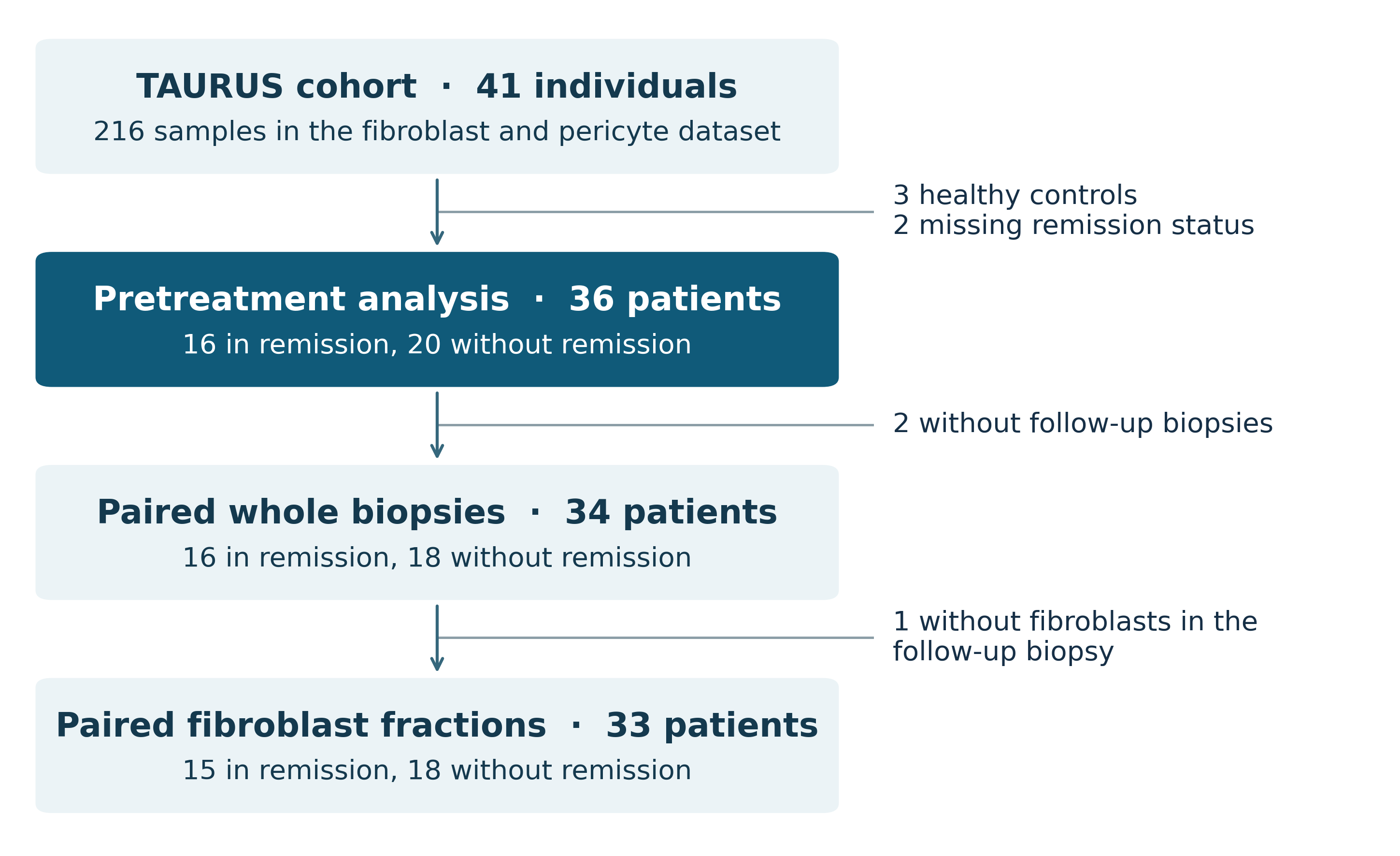

**Supplementary Figure S4.** TAURUS study population. Of 41 individuals, 36 had pretreatment biopsies and known remission status. Two patients without follow-up biopsies did not contribute paired whole-biopsy profiles. One additional patient lacked follow-up fibroblasts.

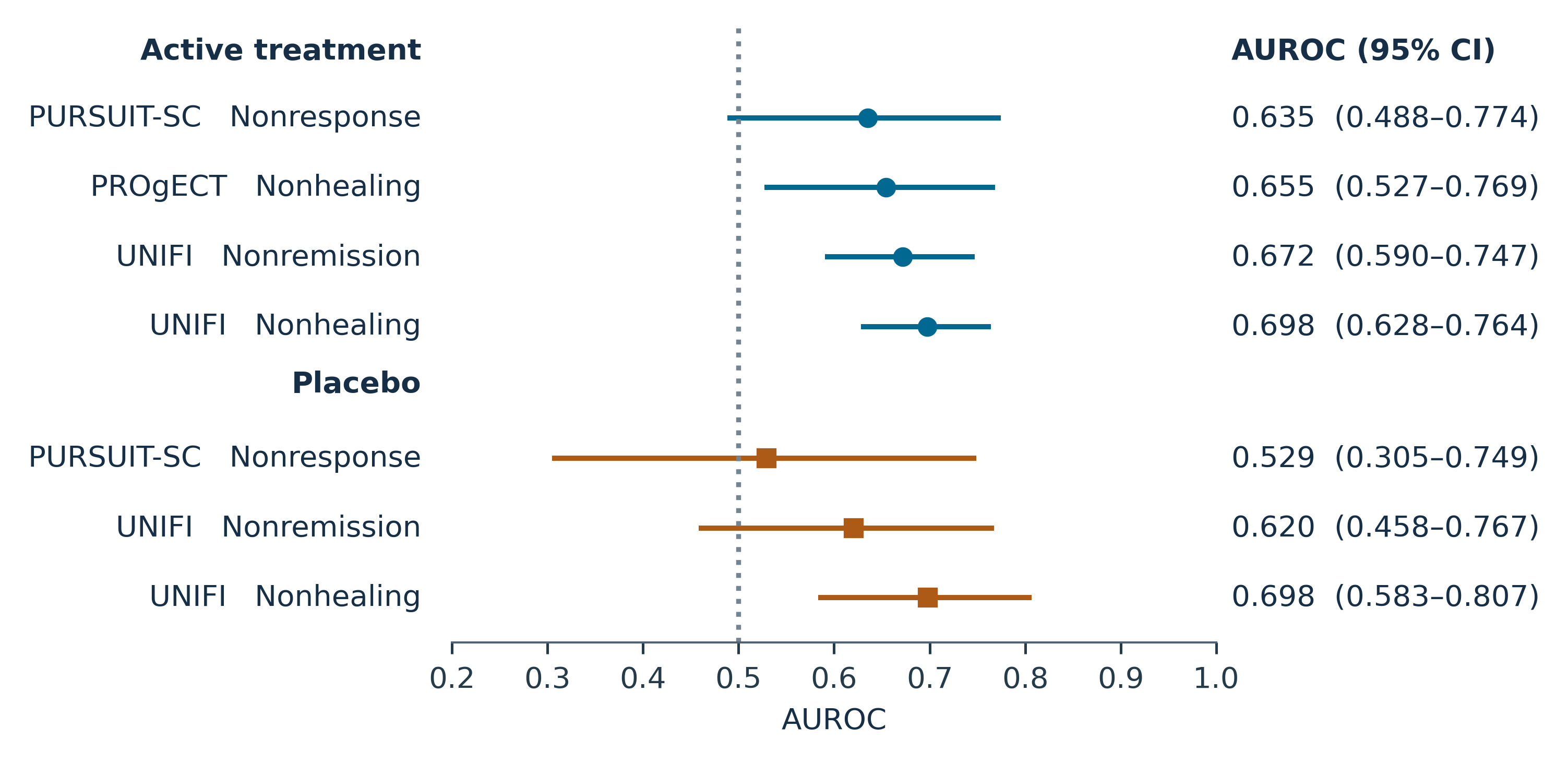

**Supplementary Figure S5.** Discrimination of adverse outcomes in the external trials. Points and lines show SIG8 AUROCs and 95% bootstrap CIs. Outcomes were assessed at week 6 in PURSUIT-SC and PROgECT and at week 8 in UNIFI. The two UNIFI outcomes overlap in participants. PROgECT had no placebo arm.

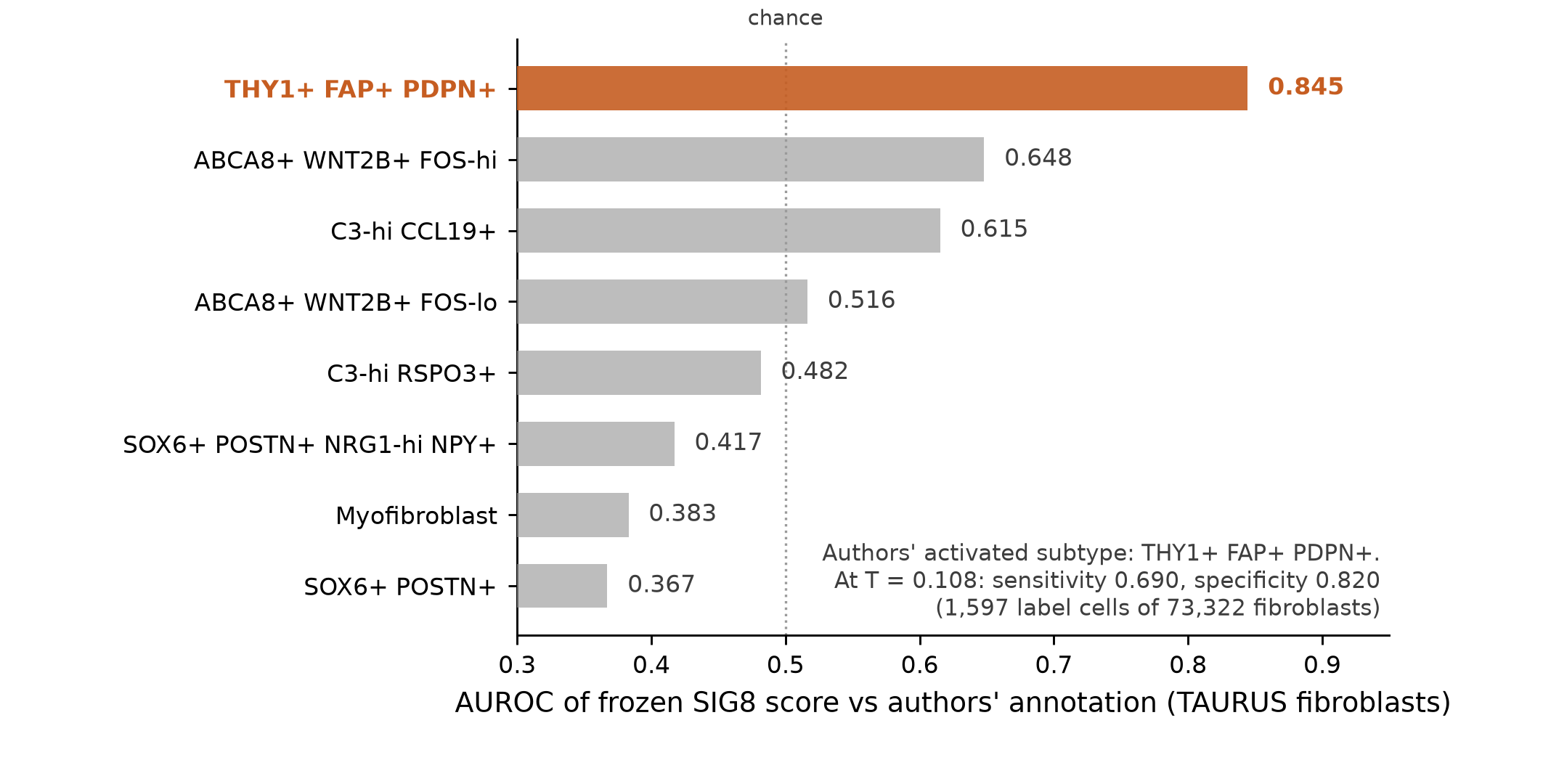

**Supplementary Figure S6.** SIG8 discrimination of the eight TAURUS fibroblast subtypes. Each subtype was compared with all other fibroblasts. The activated subtype comprised 1,597 of 73,322 cells. At T = 0.108157, sensitivity for this subtype was 0.690 and specificity was 0.820.
