## Supplementary Materials for "Prognostic and Predictive Value of an Inflammatory Fibroblast Gene Signature in Inflammatory Bowel Disease"

### Supplementary Material

*Mucosal Expression of an Inflammatory Fibroblast Gene Signature and Short-Term Outcomes in Inflammatory Bowel Disease*

### Supplementary Figures Legend

**Supplementary Figure S1. Baseline measures and changes during adalimumab treatment in TAURUS.** (a) AUROCs for nonremission using the inflammatory fibroblast fraction, fibroblast and pericyte pseudobulk SIG8 and whole-biopsy SIG8. The reference AUROC of 0.826 comes from the pooled infliximab discovery cohorts. (b) Changes in 38 evaluable cell states. Of 39 eligible states, one innate lymphocyte population had no testable variation. The plotted innate lymphocytes belong to the CD8 T-cell compartment. Reference values for whole-biopsy INFLAM6 (0.915) and the inflammatory fibroblast fraction (0.759) use the 33 patients with both measures. Asterisks indicate Benjamini–Hochberg adjusted P < 0.05.

**Supplementary Figure S2. Ligand–receptor expression and fibroblast differential expression.** (a) Minimum LIANA magnitude rank across source–target pairs in Smillie. Lower ranks indicate stronger inferred interactions. n.d., not detected. (b) Paired comparison of inflammatory and other fibroblasts after removal of mural cells in Martin (five patients). MMP1 and CXCL6 were the two significant genes outside SIG8.

**Supplementary Figure S3. Inflammatory fibroblast burden and the reconstructed GIMATS module in involved ileum.** Each point represents one of 11 patients in Martin (Spearman ρ = 0.42, P = 0.20).

**Supplementary Figure S4. TAURUS study population. Of 41 individuals, 36 had pretreatment biopsies and known remission status.** Two patients without follow-up biopsies did not contribute paired whole-biopsy profiles. One additional patient lacked follow-up fibroblasts.

**Supplementary Figure S5. Discrimination of adverse outcomes in the external trials.** Points and lines show SIG8 AUROCs and 95% bootstrap CIs. Outcomes were assessed at week 6 in PURSUIT-SC and PROgECT and at week 8 in UNIFI. The two UNIFI outcomes overlap in participants. PROgECT had no placebo arm.

**Supplementary Figure S6. SIG8 discrimination of the eight TAURUS fibroblast subtypes.** Each subtype was compared with all other fibroblasts. The activated subtype comprised 1,597 of 73,322 cells. At T = 0.108157, sensitivity for this subtype was 0.690 and specificity was 0.820.

### Supplementary Tables Legend

**Supplementary Table 1. Sensitivity analyses by stratum and baseline Mayo subscore**

The joint and leave-one-stratum-out models included SIG8, INFLAM6 and stratum fixed effects. The GSE73661 models included SIG8 and the baseline Mayo endoscopic subscore. Of 23 infliximab recipients, 4 had a subscore of 2 and 19 had a subscore of 3. The corresponding counts for vedolizumab were 16 and 25. The limited variation in endoscopic severity reduced the precision of the adjustment.

**Supplementary Table 2. Mouse datasets**

**Supplementary Table 3. Mouse fibroblasts above the SIG8 threshold (T = 0.108157)**

**Supplementary Table 4. Inflammatory fibroblast proportions and threshold sensitivity**

**Supplementary Table 5. Adding SIG8 to baseline Mayo models in PURSUIT-SC (n = 59)**

**Supplementary Table 6. Correlations and paired differences in discrimination among baseline TAURUS measures (n = 36)**

ΔAUROC is the AUROC for nonremission using the first measure minus that using the second. Intervals are patient-level bootstrap percentiles. The inflammatory fraction is the proportion of fibroblasts classified as inflammatory.

**Supplementary Table 7. Mean share of captured transcripts by cell group in pretreatment TAURUS biopsies (%)**

For each gene, each patient contributed equally if that gene was detected. A cell group absent from a patient contributed zero. Percentages describe captured RNA and may not sum to 100 because of rounding. Other stroma excludes fibroblasts and pericytes.

### Supplementary analyses

Sections S1–S8 report additional analyses. Section S9 describes the methods, S10–S11 provide further results and interpretation, and S12 reports the UNIFI analyses by SIG8 tertile.

#### S1. TAURUS resolution analyses: whole-biopsy pseudobulk and state-change screen (exploratory)

Baseline discrimination in TAURUS. The AUROC for nonremission was 0.481 (95% CI 0.279–0.678) for whole-biopsy SIG8, 0.494 (0.297–0.688) for fibroblast and pericyte pseudobulk SIG8 and 0.500 for the inflammatory fibroblast fraction. Median fibroblast and pericyte pseudobulk scores were 2.25 in remitters and 2.51 in nonremitters. Supplementary Figure S1a shows the three estimates alongside the pooled infliximab AUROC.

Exploratory continuous fibroblast scores. The median pretreatment AUCell score was zero in 24 of 36 patients. For nonremission, the AUROC was 0.541 (95% CI 0.378–0.703) using the median and 0.594 (0.397–0.794) using the mean. Correlations with whole-biopsy SIG8 were 0.597 and 0.668, respectively. The prespecified inflammatory fibroblast fraction remained the primary readout (AUROC 0.500).

State-change screen. Thirty-nine annotated states met the pairing rule (at least 20 patients with pre- and post-treatment samples). The change in whole-biopsy pseudobulk INFLAM6 discriminated remission with an AUROC of 0.889 in all 34 patients with paired whole biopsies and 0.915 in the 33 with paired fibroblast fractions (Supplementary Fig. S1b). The strongest single-state change was in colonic (non-ileal) goblet cells (change AUROC 0.938; median change −1.35 percentage points of the compartment in remitters and +1.36 in nonremitters; 31 paired patients), but its advantage over the INFLAM6 change did not pass the prespecified criterion for superiority (bootstrap 95% CI for the difference −0.109 to +0.154). Six of the 38 testable states passed Benjamini–Hochberg correction at 0.05: colonic goblet cells (adjusted P 0.0014), a colonic BEST4/OTOP2 epithelial state (adjusted P 0.0066; opposite direction, change AUROC 0.121), monocytes (adjusted P 0.012), CD4 regulatory T cells (adjusted P 0.021), colonic M-like cells (adjusted P 0.031) and glial cells (adjusted P 0.031; opposite direction, change AUROC 0.215). Innate lymphocytes of the ILC compartment had no testable change distribution. As in the main change analysis, these are associations with remission over a heterogeneous post-treatment interval (8 weeks to 1.5 years). The strongest changes were in epithelial and immune states rather than stromal states (Supplementary Fig. S1b). The two leading compartment-level signals, in monocytes and in colonic goblet cells, are consistent with the treatment-associated changes reported by Thomas et al. [1] in the same cohort.

Among nonremitters, ranking cell states by post-treatment abundance favored common populations. Ranking by fold change identified no consistent residual state.

Biopsy site (post hoc, descriptive). Median pretreatment burden was 34.7% in remitters and 24.7% in nonremitters in ileal biopsies (17 patients) and 20.2% and 21.3% in colonic biopsies including rectum (35 patients). No test was performed on the site strata, and no conclusion is drawn from them.

In a post hoc analysis restricted to patients with inflamed pretreatment biopsies (n = 35), the AUROC was 0.503 (95% CI 0.309–0.697, one-sided P = 0.493).

In post hoc analyses, the inverse association between single-cell INFLAM6 and nonremission (AUROC 0.286) persisted in Crohn’s disease (0.333) and ulcerative colitis (0.250). The disease-stratified pooled AUROC was 0.287. The association was stronger in colonic biopsies (AUROC 0.213, P = 0.004) than in ileal biopsies (0.472). After adjustment for disease and biopsy site, the odds ratio per SD was 0.45 (P = 0.092).

#### S2. Cell–cell communication (Smillie; exploratory)

**Methods. Cell–cell communication was inferred per condition with LIANA [2] (rank-aggregate method, consensus resource, minimum expression proportion 0.1, 100 permutations). A prespecified list of interactions (OSM–OSMR, OSM–LIFR, IL11–IL11RA, IL1B–SIGIRR, IL1B–IL1R1, TNF–TNFRSF1A, CCL2–CCR2, IL6–IL6R) was extracted with complex-aware matching. Interaction strength is reported as the LIANA 2.1.2 magnitude rank (range 0–1; lower values indicate stronger interactions); an interaction without a returned row is reported as not detected, so comparisons are made at the level of detection and rank, not fold change. The analysis was run on Smillie by condition and on Martin with fibroblasts split at the frozen threshold (IAF, CHI3L1-high, other). No listed interaction returned a row in Martin, because the ligands fell below the expression-proportion threshold in the ileal data. Communication results are therefore confined to Smillie and are treated as exploratory. Specificity ranks are not reported.**

Values are LIANA 2.1.2 magnitude ranks (0–1; lower values indicate stronger interactions), taking the lowest rank across source–target rows for each pair and condition; interactions without a returned row are reported as not detected. In Smillie, OSM–OSMR (myeloid sources to stromal and endothelial targets) was not detected in healthy colon and was detected at rank 1.000, the weakest value in the table, in both noninflamed and inflamed UC; detection in diseased tissue should therefore not be read as an increase in strength. OSM–LIFR was detected in all three conditions (healthy 0.602, noninflamed 0.427, inflamed 0.563). The IL11–IL11RA fibroblast loop was detected only in inflamed tissue (0.118). TNF–TNFRSF1A was detected in all conditions (0.092, 0.149 and 0.174), and CCL2–CCR2 in noninflamed (0.052) and inflamed UC (0.062) but not in healthy colon. IL6–IL6R was detected at rank 1.000 in healthy and noninflamed tissue and not in inflamed tissue. The highest-ranked interaction was the inhibitory IL1B–SIGIRR pair (0.001 in healthy colon, 0.004 in noninflamed and 0.007 in inflamed UC), whose rank weakened across conditions. IL1B–IL1R1 was not detected in any condition. No selected interaction met the detection threshold in Martin (Supplementary Fig. S2a).

#### S3. Martin state differential expression: all-comparator version, and pathway activities

In the uncorrected comparison (six patients contributing both groups), 99 genes reached significance (34 up, 65 down), of which 95 remained after program genes were excluded (30 up, 65 down). Up-regulated genes were led by MMP1 (log₂ fold change 3.67, adjusted P 3.4 × 10⁻⁴) and other co-regulated genes, whereas down-regulated genes included many mural markers (NDUFA4L2, COX4I2). Much of the apparent loss of homeostatic genes therefore came from mural cells in the comparator, which motivated the mural correction used in the main text.

**Methods. PROGENy [3] pathway activities and DoRothEA [4] transcription-factor activities were computed with decoupler [5] on pseudobulk profiles of in-state and other fibroblasts within involved Martin samples (six donors contributing both groups; paired comparison). Because several footprint genes are program genes (CXCL1, IL6 and CXCL5 in the NF-κB and TNFα footprints), activities were also recomputed with all eight program genes removed from every footprint; the recomputed values are used for interpretation, and both versions are reported in the Supplementary analyses.**

Pathway and transcription-factor activities were computed on pseudobulks of the two fibroblast groups in six donors. With n = 6, the smallest attainable two-sided Wilcoxon p value is 0.031, reached when all donors change in the same direction. Because the NF-κB and TNFα footprints contain program genes (CXCL1, IL6, CXCL5), the primary values were computed with all eight program genes removed from every footprint. In this analysis, PROGENy NF-κB (+2.095) and TNFα (+2.097) activities were higher and TGFβ activity (−1.376) lower in in-state fibroblasts, each consistently across all donors (P = 0.031); with program genes included, the values were +2.457, +2.487 and −1.073. PI3K activity was lower (−0.705, P = 0.0625). DoRothEA AHR (−0.92) and ARNT (−1.25) activities were lower in all donors (P = 0.031) in the ruler-excluded computation.

#### S4. IAF burden and the GIMATS module (exploratory)

**Methods. In Martin, per-patient composition shares were computed from whole-data clusters. The GIMATS module is the resistance-associated cellular module defined by Martin et al. [6] from single-cell data (IgG plasma cells, inflammatory mononuclear phagocytes, activated T cells and stromal cells) and subsequently projected into bulk cohorts. We reconstructed its four components from the deposited cluster structure (IgG plasma cells: the IGHG1-high plasma cluster; inflammatory mononuclear phagocytes: the single myeloid cluster, IL1B/OSM-expressing; activated T cells: the GZMK/NKG7/IFNG-high T cluster; stromal cells: the fibroblast cluster) and correlated per-patient IAF burden (the state’s share of fibroblasts, the primary readout of this paper) with the reconstructed module total across the 11 involved samples (Spearman, with bootstrap confidence intervals). Correlations against broad compartment shares were computed as a control (Supplementary analyses S4). The analysis is reported in the Supplementary analyses (S4).**

The GIMATS module comprises four defined subsets (IgG plasma cells, inflammatory mononuclear phagocytes, activated T cells and stromal cells) and is not equivalent to the corresponding broad compartments, so it was reconstructed subset by subset from the deposited cluster structure (above). Per-patient burden, defined as the proportion of fibroblasts in the state, was not detectably correlated with the reconstructed module total across the 11 involved samples (Spearman r = 0.418, P = 0.201). Given n = 11 and a zero-inflated burden distribution, the confidence interval is wide, and the result does not demonstrate independence. The module’s stromal component is the fibroblast cluster as a proportion of all cells, whereas burden is a proportion within fibroblasts, so the two quantities have different denominators.

Correlations between burden and the proportions of plasma cells, myeloid cells and T cells were 0.19, 0.03 and −0.18, respectively (Pearson r). These broad compartments include cells outside the GIMATS subsets.

#### S5. Joint integration of the Smillie and Martin cohorts

**Methods. To test whether the per-cohort states represent one shared state, the circuit compartments of the two count-based human cohorts were integrated: stromal and myeloid cells from Smillie et al. and fibroblast (cluster 10) and myeloid (cluster 4) cells from Martin et al. were concatenated on shared genes and integrated with scVI [7] (30 latent dimensions, batch = cohort, 25 epochs), followed by neighbourhood graph construction, UMAP embedding and Leiden clustering (resolution 0.6) in the latent space (68,476 cells, 26 clusters). The joint IAF cluster was defined as the fibroblast cluster with the highest mean program score. Martin subcluster identity was not carried into the integrated object, so the overlap between Martin cells in the joint IAF cluster and the Martin-only IAF set could not be computed cell by cell, and the Martin content of the joint cluster is reported as a composition share. The pre-normalized Kinchen matrices could not enter the count-based model and were projected at program-score level only.**

In a supporting cluster-based analysis, joint scVI integration of the Smillie and Martin circuit compartments (68,476 cells) yielded 26 clusters. The cluster rule selected a single joint IAF cluster (cluster 16; 1,093 cells; mean program score 0.822, compared with 0.664 for the next-highest fibroblast cluster), whose cohort composition resembled that of the joint object (14.5% Martin cells versus 13.7% overall). Joint-space proportions followed the per-cohort pattern (Smillie healthy 0.00%, noninflamed 0.97%, inflamed 7.89%; Martin uninvolved 0.06%, involved 11.81%). Proportions in Smillie were lower than the author-label estimates because a second high-scoring Smillie fibroblast cluster (cluster 23; 329 cells) was not part of the joint cluster, so the joint definition captures a stricter shared subset of the state. Because Martin subcluster identity was not carried into the integrated object, the Martin cells in the joint cluster (about 158 by composition) could not be intersected with the 148-cell Martin-only IAF set. The data therefore show that inflammatory fibroblasts from the two cohorts occupied one joint cluster in proportion to the joint object rather than separating by cohort. The CHI3L1-high population did not join this cluster but formed a Martin-only fibroblast cluster with a lower program score (cluster 21; 442 cells; score 0.208), and it is not included in the AUCell-defined state.

#### S6. Deconvolution: solver detail

Neither method met both accuracy criteria. For true inflammatory fibroblast fractions of 0, 0.05, 0.10 and 0.20, median DWLS estimates were zero. At true fractions of 0.35 and 0.50, the estimates were 0.10 and 0.24. NNLS estimates ranged from 0.71 to 0.81 even when the true fraction was zero. On the log scale, both methods returned zero at every level. We therefore interpreted bulk SIG8 as a tissue expression score.

#### S7. Misclassification-corrected proportions (illustrative)

Applying the Rogan–Gladen estimator with the calibration sensitivity (0.792) and specificity (0.893) gives corrected medians of 0% (healthy), 0% (noninflamed) and 6.6% (inflamed) in Smillie; 0% (uninvolved) and 37.4% (involved) in Martin; 0% (healthy) and 55.1% (UC) in Kinchen human; and, in TAURUS pretreatment samples, 17.8% in remitters and 16.5% in nonremitters. Corrected instead with the TAURUS label-validation operating point (sensitivity 0.690, specificity 0.820), the TAURUS medians are 9.5% and 7.8%. These values are illustrative: they assume that the calibration operating characteristics transfer across cohorts, which the cross-species analysis shows need not hold, and no conclusion in the main text depends on them.

#### S8. Cross-species application in three mouse datasets (descriptive)

**Mouse colitis.** In three DSS colitis datasets the state rose with injury and declined during resolution, but the human threshold did not transfer quantitatively across species: in one dataset 47% of healthy mouse fibroblasts were called in-state. These analyses are descriptive; the datasets and state shares are listed in Supplementary Tables 2 and 3.

**GSE148794 (whole-colon DSS time course).** At the fixed threshold, 3.26% of fibroblasts were in the state in controls, 8.85% at day 3, 21.40% at day 6, 18.38% at day 9, 9.54% at day 12 and 10.07% at day 15; the state rose at peak inflammation and declined during resolution. Fibroblast numbers fell over the time course, so the late time points rest on small denominators. In the treatment arm, the proportions were 24.54% with DSS plus PBS, 11.54% with DSS plus Serpina3n and 1.04% in untreated controls. This arm (30 libraries across three groups) provides a single descriptive comparison without per-animal data, and we do not interpret the difference mechanistically.

**Jasso et al. chronic DSS (stroma-enriched).** Pooled proportions were 13.28% in water-treated and 22.15% in chronic DSS-treated mice. Control fibroblasts in this stroma-enriched preparation carried substantial program signal, so the dataset supports the direction of change but not a quantitative comparison.

**Kinchen mouse arm.** Both arms were scored on the same harmonised 14,038-gene universe. Healthy mouse fibroblasts nevertheless scored 47.21% at the human threshold, and DSS fibroblasts 82.30%. Each condition is a single pooled library, so within-condition variability cannot be estimated. The high baseline has an identifiable source: in healthy mouse fibroblasts, the program was carried almost entirely by Cxcl1 (detected in 79.5% of cells) and Il6 (48.7%), whereas the other six genes were nearly absent (detection ≤5.6%) and were induced by DSS (for example, Cxcl5 detection 0.030 to 0.717 and Mmp3 0.045 to 0.662). A rank-based score converts this constitutive two-gene expression into above-threshold cells. A threshold calibrated on human annotations therefore does not mark the same point on the mouse score distribution, and equivalence of the score scale across species was not established. Within mouse, the change was in the same direction as in human tissue, and we use the threshold across species for direction and dynamics only.

#### S9. Supplementary Methods

(i) Cohort descriptions. Smillie et al. (2019) [8], ulcerative colitis (UC) colon atlas (Single Cell Portal SCP259): the processed count matrix (365,492 cells × 18,172 genes) was obtained from the scverse example-data server and used as deposited. The matrix carries the original authors’ annotations (51 cell subsets with hierarchical major labels) and sample metadata. The cohort comprises 12 healthy subjects and 18 UC subjects, the UC subjects contributing paired inflamed and noninflamed biopsies. This cohort is the ruler’s calibration cohort (below). (ii) Martin et al. (2019) [6], Crohn’s disease (CD) ileum (GEO GSE134809): per-sample count matrices for the 22 ileal tissue samples (11 involved, 11 uninvolved, from 11 patients; surgical resection specimens) were assembled from the series RAW archive; the 9 peripheral-blood samples in the series were excluded (different compartment). The series has no healthy arm; the contrast is involved versus uninvolved ileum within patients. (iii) Kinchen et al. (2018) [9] (GEO GSE114374): the deposited human healthy-colon and UC expression matrices were used as provided. These matrices are stromal/mesenchymal-enriched and contain pre-normalized expression values rather than raw counts; the cohort therefore contributes abundance and program-score readouts but no count-based differential expression, and because the deposited libraries pool donors (n = 2 libraries per condition) it is reported descriptively, without patient-level tests. (iv) Mouse arms: the mouse healthy and DSS colitis matrices of the same series (GSE114374); the stroma-enriched chronic-DSS colon dataset of Jasso et al. (2022) [10] (GEO GSE172261; water versus three-cycle chronic DSS); and the whole-colon DSS time course GEO GSE148794 (control and days 3, 6, 9, 12, 15, plus a Serpina3n treatment arm: no treatment, DSS + PBS, DSS + Serpin). (v) TAURUS (Thomas et al., 2024) [1], a single-cell cohort of intestinal biopsies from biologic-naïve patients with Crohn’s disease or ulcerative colitis treated with adalimumab, with paired pre- and post-treatment samples and remission labels (GEO GSE282122; analysis object via Zenodo, doi:10.5281/zenodo.14007626). The deposited fibroblast-and-pericyte object (103,053 cells) carries the authors’ annotations (patient, disease, site, treatment timepoint, inflammation status and score, remission status).

Preprocessing and quality control. Count data (Smillie, Martin) were processed with one template: raw counts retained in a separate layer, cells with fewer than 200 detected genes removed, libraries normalized to 10,000 counts per cell and log-transformed. Highly variable genes (3,000, with condition as batch key) were used for principal-component analysis, neighbourhood graph construction, UMAP embedding and Leiden clustering (resolution 0.5) for compartment definition. The pre-normalized Kinchen matrices were used as provided after the same cell-level quality gates. Martin samples were assembled per sample, quality-controlled with the same gates, and clustered jointly (15 clusters), with all 22 samples represented across clusters.

Annotation. For Smillie, the authors’ published subset labels were used directly. For Martin and Kinchen, clusters were annotated from canonical markers (EPCAM, COL1A1/DCN, PECAM1, PTPRC, CD3D, MS4A1, JCHAIN, LYZ, S100A8). In Martin, this resolved epithelial (clusters 5, 6), T (0, 1, 8, 9), B (2), plasma (3, 7, 12, 13), myeloid (4), fibroblast (10) and endothelial (11) compartments.

AUCell scoring. We ranked genes within each cell and measured the area under the recovery curve for the signature genes [11]. The rank window comprised the top 832 of 16,632 human genes or 702 of 14,038 mouse genes. We assigned absent genes zero expression, ranked them last and broke ties by gene order in the reference list. We retained gene sets with at least one detected target. A fixed reference prevents changes in the gene list across batches, although sequencing depth can still affect the ranks. CXCL8 was absent from the human reference. Single-cell INFLAM6 therefore used S100A8, S100A9, IL1B, LCN2 and REG1A. For mouse analyses we harmonized gene symbols before taking the intersection of the mouse datasets. Five of seven matrices used Chil1 for Chi3l1.

**Readout and denominators.** A cell was called in-state if its AUCell score was at or above T, and state abundance was expressed as the proportion of fibroblasts called in-state. The fibroblast compartment was defined per cohort: in Smillie, the eight published fibroblast clusters; in Martin, whole-data cluster 10 (re-clustered for the supplementary analyses); in Kinchen human and mouse, whole-data clusters in which more than half of cells expressed COL1A1; in Jasso, the authors’ fibroblast labels in the stroma-enriched object; in GSE148794, the COL1A1-rule fibroblast clusters of the whole-colon object; and in TAURUS, the authors’ fibroblast annotation. Because the readout is a proportion of fibroblasts, it describes state composition within the compartment and not compartment size.

**Negative controls.** Twenty random eight-gene sets and twenty eight-gene sets matched to SIG8 by expression decile were drawn with a fixed seed from genes expressed in at least 1% of Smillie fibroblasts. Each set was scored on the common universe and calibrated against the same label, and the resulting AUROC distributions were compared with that of SIG8.

**Cluster-based sensitivity analysis. As an alternative definition, the state was taken as the fibroblast subcluster with the highest mean scanpy [12] score_genes value for the nine-gene set (in mouse, all subclusters with a mean score above 0.5). Fibroblast subclustering was repeated at Leiden resolutions of 0.3, 0.5, 0.8, 1.0, 1.5 and 2.0, and the readout was recorded at each. The joint-integration analysis (Supplementary analyses S5) also uses this cluster-based definition.**

Misclassification correction. Because calibration specificity was 0.893, observed proportions include a false-positive component of about 10.7% of non-state fibroblasts. Misclassification-corrected proportions, calculated for each subject with the Rogan–Gladen estimator, corrected = (observed − (1 − specificity)) / (sensitivity − (1 − specificity)), using the calibration sensitivity (0.792) and specificity (0.893), are reported in the Supplementary analyses (S7) as an illustrative correction; negative values were set to zero before group medians were taken.

Pseudobulk differential expression. Count-based differential expression was performed with DESeq2 [13] (pydeseq2) on pseudobulk profiles, with counts summed per subject × condition × cell label (Smillie) or per sample × state (Martin). Groups with fewer than 20 cells were excluded, and genes were retained if they had at least 10 counts in at least 3 samples. In Smillie, inflamed and healthy tissue were compared per label and per major compartment. In Martin, fibroblasts called in-state were compared with the remaining fibroblasts within involved samples in a paired design (~ donor + state) restricted to patients contributing both groups. Because the groups are defined by the program score, program genes recovered by this contrast are reported separately and are not interpreted. (The 25-gene signature SIG25, used as a bulk comparator, was derived from a cluster-based version of this contrast.) Mural-cell correction. Many Martin non-state fibroblasts expressed a mural (pericyte/smooth-muscle) program. Cells with at least two detected genes among RGS5, NDUFA4L2, COX4I2, MCAM, PPP1R14A, ACTA2, MYH11 and NOTCH3 were flagged as mural and removed from the comparator, and the paired analysis was repeated. The mural-removed analysis is presented in the main text and the uncorrected analysis in the Supplementary analyses, with the number of contributing patients (at least 20 cells in both groups) stated for each. Kinchen data were not used for differential expression because raw counts are unavailable.

Discovery cohorts. We selected SIG8 on the basis of observed discrimination. No primary comparison was prespecified and P values were unadjusted for multiplicity. The infliximab endpoints were histologic healing at week 8 in GSE12251, response at weeks 4–6 in GSE16879, clinical response at week 8 in GSE23597 and endoscopic response at week 4 or 6 in GSE73661. GSE12251, GSE16879 and GSE73661 originated in Leuven and may include overlapping patients. In GSE73661 we examined infliximab recipients with a baseline Mayo endoscopic subscore of 3 separately and evaluated the same scores in vedolizumab recipients.

External trials. For the primary comparison in each cohort, we used week-6 clinical response in PURSUIT-SC, week-6 mucosal healing in PROgECT and week-8 clinical remission in UNIFI. We also examined remission in PROgECT and healing in UNIFI. We coded failure to achieve the endpoint as the event. All bulk cohorts included all eight SIG8 genes, all six INFLAM6 genes and OSM.

The external analyses were not preregistered. Scoring and covariate adjustment were prespecified. Endpoint selection reflected the available trial labels. Placebo comparisons, interaction tests and meta-analyses were post hoc.

Deconvolution: reference construction and validation. The reference was built from the Smillie and Martin single-cell objects: fibroblasts were labeled IAF or non-IAF at the frozen threshold (AUCell ≥ 0.108), and the remaining cells were grouped into six compartments (epithelial, B/plasma, T/NK, myeloid, endothelial, other) according to the published annotations. Smillie donors were split 70/30 into reference and validation sets. Group profiles were computed as means of normalized counts in linear space, up to 60 marker genes per group were selected by log fold change and detection fraction, and the signature matrix was restricted to these markers. Two solvers were evaluated: damped weighted least squares (DWLS) and unweighted non-negative least squares (NNLS). Validation pseudobulks were assembled from held-out donors with the IAF fraction of the fibroblast compartment set to 0, 0.05, 0.10, 0.20, 0.35 or 0.50 (800 fibroblasts against a 3,000-cell background drawn from the remaining compartments; four replicates per level). Probe-to-gene mapping for the bulk cohorts used the full GEO platform annotation tables.

Paired analyses. For each cell state with at least 20 paired patients, we compared changes in its fraction of the parent compartment between remitters and nonremitters using Mann–Whitney tests with Benjamini–Hochberg correction. Superior discrimination required the lower limit of the bootstrap 95% CI for the paired AUROC difference versus the change in whole-biopsy INFLAM6 to exceed zero.

Sensitivity to AUCell implementation. Batch-specific filtering of genes with zero counts made scores sensitive to batch composition. In TAURUS, batchwise scoring at T = 0.107229 yielded an AUROC of 0.4875 (95% CI 0.291–0.682). With a fixed gene universe, the AUROC was 0.4938 at the same threshold and 0.5000 at the recalibrated threshold (T = 0.108157).

Software. Analyses were performed in Python. Exploratory and cluster-based analyses used Python 3.11 with scanpy 1.11, anndata 0.11, scvi-tools 1.4.2, pydeseq2 0.4 and decoupler 2.2.0 (numpy 1.26, scipy 1.12). AUCell scoring (frozen implementation, released with this paper) and calibration, patient-level statistics, the GIMATS reconstruction, mural-corrected differential expression, bulk logistic models and bootstrap intervals, TAURUS scoring and the LIANA analysis (liana 2.1.2) used scanpy 1.12.6, anndata 0.13.4, decoupler 2.3.1, pydeseq2 0.6.0, statsmodels 0.15 and scikit-learn 1.9.1.

Discovery and validation. We averaged the two baseline biopsies for one GSE23597 participant before scoring. In GSE73661, vedolizumab response was assessed at the first available endoscopy (27 at week 6, 13 at week 12, one at week 52). Figure 3d shows timing sensitivities. We used the active arm as the reference for projected placebo AUROCs. Interaction models, including the placebo reference coefficient, tertiles and control gene sets used pooled-arm standardization. We also fitted separate placebo models.

Incremental discrimination. In each external trial we used the same five stratified patient folds (three if either outcome group contained fewer than 10 patients) for both models. We fitted gene and score standardization in the training data only. We averaged out-of-fold AUROC differences over 20 repeats and reran cross-validation in 1,000 patient bootstrap samples, keeping repeated copies in the same fold. We adjusted the three primary likelihood-ratio tests by the Holm method. We applied the same procedure to the pooled discovery cohorts with stratum fixed effects and to the vedolizumab arm. Direct AUROC comparisons used 2,000 paired stratified bootstrap samples (seed 4701). The Li proxy averaged standardized expression of IL11, PI15, IL13RA2, TWIST1 and TNFRSF11B without weights. It differs from the published Extra Trees classifier.

Absolute treatment differences in UNIFI. At 41 equally spaced SIG8 values within the overlap of the arms’ 5th–95th percentile ranges, we estimated each patient’s outcome probability under each treatment, retaining observed INFLAM6 values. We averaged the differences across patients. Pointwise 95% intervals used 2,000 bootstrap refits stratified by arm. Shading identifies values at which at least half of the modeled score pairs fell outside the 95% data ellipse (squared Mahalanobis distance above the 95th percentile of a χ² distribution with 2 degrees of freedom). Intervals for observed differences within tertiles used 2,000 bootstrap samples stratified by arm and tertile.

TAURUS. We processed the raw matrix in blocks of 10,000 cells. We used the six fibroblast labels from the major annotation and separated pericytes from other stroma. Other groups followed the bucket annotation. Baseline scores were computed for all 36 patients. The threshold of 20 fibroblasts applied only to sensitivity analysis iii. We averaged biopsy-level state fractions per patient and separately calculated the mean AUCell score across all pretreatment fibroblasts from each patient, weighting each cell equally. Counts were summed by patient and time point, converted to log(1 + counts per million), standardized per gene using pretreatment patients and averaged. Post-treatment samples used the same reference.

Continuous AUCell scores. Because 24 of 36 patients had a median score of zero, we also examined the patient-level mean in a post hoc analysis to reduce ties. Section S1 reports both estimates.

For each gene, we divided the captured counts for each cell group by all counts for that gene per patient. We averaged shares across patients with detectable expression (34–36 per gene), assigning zero to absent groups. Expression and detection medians were calculated for patients with cells in that group. We used 2,000 patient bootstrap samples for rank correlations and stratified resampling by outcome for paired AUROC differences. Figure 6e uses the primary 10,000-sample interval for the inflammatory fibroblast fraction and the pseudobulk intervals shown in Supplementary Figure S1a. The exploratory mean AUCell interval used 2,000 outcome-stratified resamples (seed 4701).

IL6 annotation checks. All 60,204 cells classified as B cells carried the broad annotation B. In 36 pretreatment patients, 2,239 of 28,874 B cells had detectable IL6. Subtypes included memory, follicular, intermediate and GC-like B cells. At least one of CD79A, MS4A1 and CD79B was detected in 98.1% of IL6-positive and 95.0% of IL6-negative B cells. The original doublet classifier flagged none of the all 28,874 baseline B cells and all 32,210 baseline fibroblasts. In a separate sensitivity analysis, excluding the top decile of doublet scores within each cell group changed pooled IL6 detection from 7.75% to 7.97% in B cells and from 4.62% to 4.67% in fibroblasts. Median patient-level detection was 6.99% in B cells and 3.31% in fibroblasts. A single IL6 UMI was detected in 1,416 of 2,239 positive B cells (63%) and 766 of 1,489 positive fibroblasts (51%). These checks cannot exclude ambient RNA.

#### S10. Additional Results

Negative controls. The calibration was not reproduced by arbitrary genes. Twenty random eight-gene sets calibrated in the same way reached a median AUROC of 0.485 (maximum 0.686), and twenty expression-matched sets a median of 0.570 (maximum 0.730), compared with 0.903 for SIG8 (Fig. 1c). A cluster-based definition, by contrast, was highly sensitive to clustering resolution: in Kinchen human fibroblasts, the UC state proportion ranged from 0.28% to 38.42% across Leiden resolutions of 0.3–2.0. In Smillie, the same rule gave a stable inflamed readout (10.9–11.4%) because the state coincides with an author-defined label. A definition that depends on a dataset-specific clustering parameter cannot support comparisons across datasets, whereas a fixed threshold can be applied identically to each.

Smillie pseudobulk differential expression. Pseudobulk differential expression in Smillie, based on the authors’ labels rather than the threshold, was consistent with these abundance data at the compartment level. Comparing inflamed with healthy tissue, the myeloid compartment had 1,550 differentially expressed genes, including S100A8 (log₂ fold change +4.60, adjusted P 0.003), S100A9 (+2.00, adjusted P 0.004) and CHI3L1 (+3.79, adjusted P 0.035), and the stromal compartment had 3,568, including IL13RA2 (+6.33, adjusted P 0.0016), CHI3L1 (+5.15, adjusted P 0.0006) and the OSM receptor OSMR (+0.65, adjusted P 0.013). The inflammatory fibroblast and inflammatory monocyte labels could not be compared with healthy tissue because both populations are essentially absent from healthy colon (fewer than three healthy pseudobulk groups), and the inflamed versus noninflamed contrast within these labels returned no differentially expressed genes. Between inflamed and noninflamed UC, the program was already expressed by the state; what differed was the number of cells carrying it.

Per-patient burden distribution. Per-patient burden was right-skewed in both cohorts that supported patient-level analysis, with most patients at low values and a minority at high values (Fig. 2). In inflamed Smillie biopsies, per-subject proportions ranged from 2.8% to 94.4% of fibroblasts (healthy, 0–15.2%; noninflamed, 0.2–76.8%). Two noninflamed Smillie samples had high proportions (68.3% and 76.8%) on large fibroblast denominators (293 and 988 cells), indicating that the state can occupy a large fraction of fibroblasts in endoscopically noninflamed mucosa. Whether burden predicts outcome was tested in TAURUS (below).

State-associated differential expression after mural correction. Within involved Martin samples, in-state fibroblasts were compared with the remaining fibroblasts in a paired design. Because the groups are defined by the program score, program genes recovered by this comparison were set aside, and mural cells were removed from the comparator (Methods; the uncorrected analysis is reported in the Supplementary analyses S3).

Five genes differed between groups after removal of mural cells (Supplementary Fig. S2b). Of these, MMP1 (log₂ fold change 3.325, adjusted P = 1.2 × 10⁻⁴) and CXCL6 (1.635, adjusted P = 1.5 × 10⁻⁵) were outside SIG8. Correlated expression is expected when the groups are defined by a transcriptional score. These results in five patients provide limited evidence about the identity of the cells. Section S3 reports pathway and transcription factor activities.

Among 19 infliximab recipients with a Mayo endoscopic subscore of 3 in GSE73661, AUROCs were 0.872 for SIG8 (95% CI, 0.667–1.000), 0.692 for INFLAM6 (0.410–0.923) and 0.679 for OSM (0.385–0.923) (Fig. 3c). The corresponding estimate for SIG9 was 0.859.

West et al. [14] and Friedrich et al. [15] described associations between mucosal inflammation and treatment failure. Li et al. [16] derived a five-gene classifier using several of the same cohorts. Our comparison used the mean standardized expression of those five genes.

PROgECT remission sensitivity. The remission sensitivity analysis pointed the same way (AUROC 0.606; adjusted OR 1.96, P = 0.25) but rested on 11 remitters.

**Relation to inflammation.** Pretreatment burden correlated moderately with the authors’ annotated inflammation score (Spearman r = 0.439, P = 0.0074, n = 36), and post-treatment burden more strongly (r = 0.587, P = 0.00033, n = 33).

#### S11. Supplementary Discussion

Inflammatory fibroblast abundance varied with tissue injury. In the mouse time course, the fraction rose to 21.4% on day 6 and 18.4% on day 9, then fell to 9.5%–10.1% on days 12–15 (Supplementary Table 3). In TAURUS, the fraction decreased with remission. In Smillie, however, two noninflamed samples had high fractions (68.3% and 76.8% among 293 and 988 fibroblasts, respectively). Histologic data were unavailable to assess whether microscopic inflammation persisted in these biopsies.

Several mechanisms could link mucosal gene expression to outcomes across drug classes. Inflammation may influence antibody exposure, and longstanding tissue injury may be less responsive to treatment. We lacked trough concentrations, antidrug antibody measurements and detailed disease histories to examine these possibilities. In addition, epithelial and myeloid cells contributed to bulk SIG8. The deconvolution experiments in S6 indicate that differences in bulk expression cannot be translated directly into differences in inflammatory fibroblast abundance.

Vedolizumab and oncostatin M. For vedolizumab, the OSM literature itself is divided: Verstockt et al. reported that higher mucosal OSM predicted primary nonresponse to vedolizumab as well as to anti-TNF therapy [17], whereas Bertani et al. found that serum OSM predicted mucosal healing under anti-TNF therapy but not under vedolizumab [18]. In the vedolizumab arm analyzed here, mucosal OSM discriminated nonresponse to much the same degree as the program score (AUROC 0.774 versus 0.757), in line with the mucosal result.

Signalling direction and IL-11. The direction of signaling cannot be inferred from expression or communication analyses. Perturbation studies provide this evidence for OSM blockade in chronic colitis [14], IL-1 receptor blockade in human tissue ex vivo [15] and loss of the IL-1-family receptor SIGIRR [19]. For IL-11, the evidence conflicts: stromal overexpression causes fibro-inflammatory bowel disease in mice [20], whereas deletion of Il11 or Il11ra1 worsens acute DSS colitis [21].

#### S12. UNIFI outcomes by SIG8 tertile and negative controls (post hoc)

Week-8 mucosal healing (Fig. 5a,b). Tertiles were defined across treatment arms. With pooled standardization, the AUROC was 0.698 for ustekinumab and 0.699 for placebo, compared with 0.698 in both arms using the active arm as reference. From the lowest to the highest tertile, healing occurred in 32/116 (27.6%), 19/120 (15.8%) and 5/122 (4.1%) ustekinumab recipients and in 17/65 (26.2%), 6/60 (10.0%) and 4/59 (6.8%) placebo recipients. The absolute differences in percentage points were 1.4 (95% CI, −12.7 to 14.3), 5.8 (−4.2 to 15.8) and −2.7 (−10.3 to 4.0). The difference between treatment effects in the lowest and highest tertiles was 4.1 points (−10.9 to 18.3).

Week-8 clinical remission (Fig. 5d,e). From the lowest to the highest tertile, 25/117 (21.4%), 18/122 (14.8%) and 6/125 (4.8%) ustekinumab recipients achieved remission, compared with 7/66 (10.6%), 4/61 (6.6%) and 3/59 (5.1%) placebo recipients. Absolute differences in percentage points were 10.8 (95% CI, 0.6 to 21.5), 8.2 (−0.8 to 17.2) and −0.3 (−7.1 to 6.3). The difference between treatment effects in the lowest and highest tertiles was 11.0 points (−1.5 to 22.9).

**Negative controls. Twenty random eight-gene sets and twenty eight-gene sets matched to SIG8 by mean-expression decile were scored in UNIFI by the same procedure. For week-8 nonhealing, AUROCs on the ustekinumab arm were: random sets median 0.487, maximum 0.662; expression-matched sets median 0.481, maximum 0.610. On the placebo arm: random median 0.527, maximum 0.684; matched median 0.469, maximum 0.634. The SIG8 score (0.698 and 0.699) exceeded all 40 control sets in both arms, which argues against comparable discrimination by an arbitrary eight-gene set. This comparison does not establish fibroblast specificity.**
